# Stochastic clustered protocadherin diversity modulates engram formation and memory function

**DOI:** 10.64898/2026.12.22.776227

**Authors:** Clara Ortega-de San Luis, Olivier Clément, Charles A. Herring, Daniel Poppe, Ji Kevin Li, Gabrielle Guillaume Boulaire, Lydia C. Marks, Ryan Lister, Tomás J. Ryan

## Abstract

Memories are formed through neuronal ensembles called engrams, but the molecular mechanisms governing neuronal recruitment and synaptic specificity within engrams remain unclear. Clustered protocadherins, a large group of cell-surface proteins, generate vast neuronal surface identities through combinatorial gene expression and are therefore strong candidates for enabling these processes. Using spatial transcriptomics, single-nucleus RNA sequencing, and engram tagging, we defined clustered protocadherin expression across the hippocampus and identified an enrichment of gamma isoforms in recently activated neurons. Combining engram cell tagging with genetic gain- and loss-of-function approaches, we demonstrated that altering clustered protocadherin diversity, particularly gamma isoforms, modulates engram allocation, reactivation and function. These findings identify clustered protocadherin diversity as a dynamic molecular code regulating engram formation and memory function.

## Introduction

The brain learns and incorporates information through changes to specific ensembles of neurons called engrams (*1*, *2*). Although the acquisition of information is often viewed as an instructive process, biological information systems such as the genome and the immune system are known to work through a process of diversity followed by selection and amplification (*3*). In line with this principle, sparse sub-sets of neurons are known to be allocated to specific engrams based on their cellular state and activity during salient experiences. These selected neurons are then modified by plasticity processes to store memories, and are thereafter necessary and sufficient to elicit the recall of the given memory (*4*). The formation of highly specific connections between engram cells sustains learning and memory (*5–8*). Indeed, structural connectivity patterns between engram cells are modified by learning (*9*, *10*), and represent a physical substrate of memory persistence (*11–13*). While the formation of these precise connections between engram cells is critical for information encoding, the cellular and molecular mechanisms underlying this specificity remain largely unknown (*14*, *15*).

Synapse formation is a dynamic and highly plastic process that contributes to neural development and activity-dependent plasticity in adults (*16*) . It involves transcellular synaptic proteins (*17*, *18*), including neuroligins, cadherins, and protocadherins. Clustered protocadherins (cPcdhs) are a superfamily of adhesion molecules that play a critical role determining synapse wiring (*19*, *20*) and dendritic self-avoidance (*21*). In mice, cPcdhs exhibit extensive isoform diversity, encoded by 58 genes arranged in three tandem clusters (*α*, *β*, *γ*) (Fig. 1A) (*22–24*). In neurons, *cPcdhs* are stochastically and independently expressed, producing vast combinatorial diversity in cPcdh profiles across cells (*20*, *25–29*). In addition, cPcdh proteins form heteroclusters that establish homophilic interactions (*20*, *30*) at the cell surface, acting as cellular recognition units. Together, the combinatorial expression and multimerization of cPcdhs create immense genetic and structural diversity in molecular identities that function as unique barcodes (*31*), providing neurons with a complex and specific recognition code.

**Figure 1.**
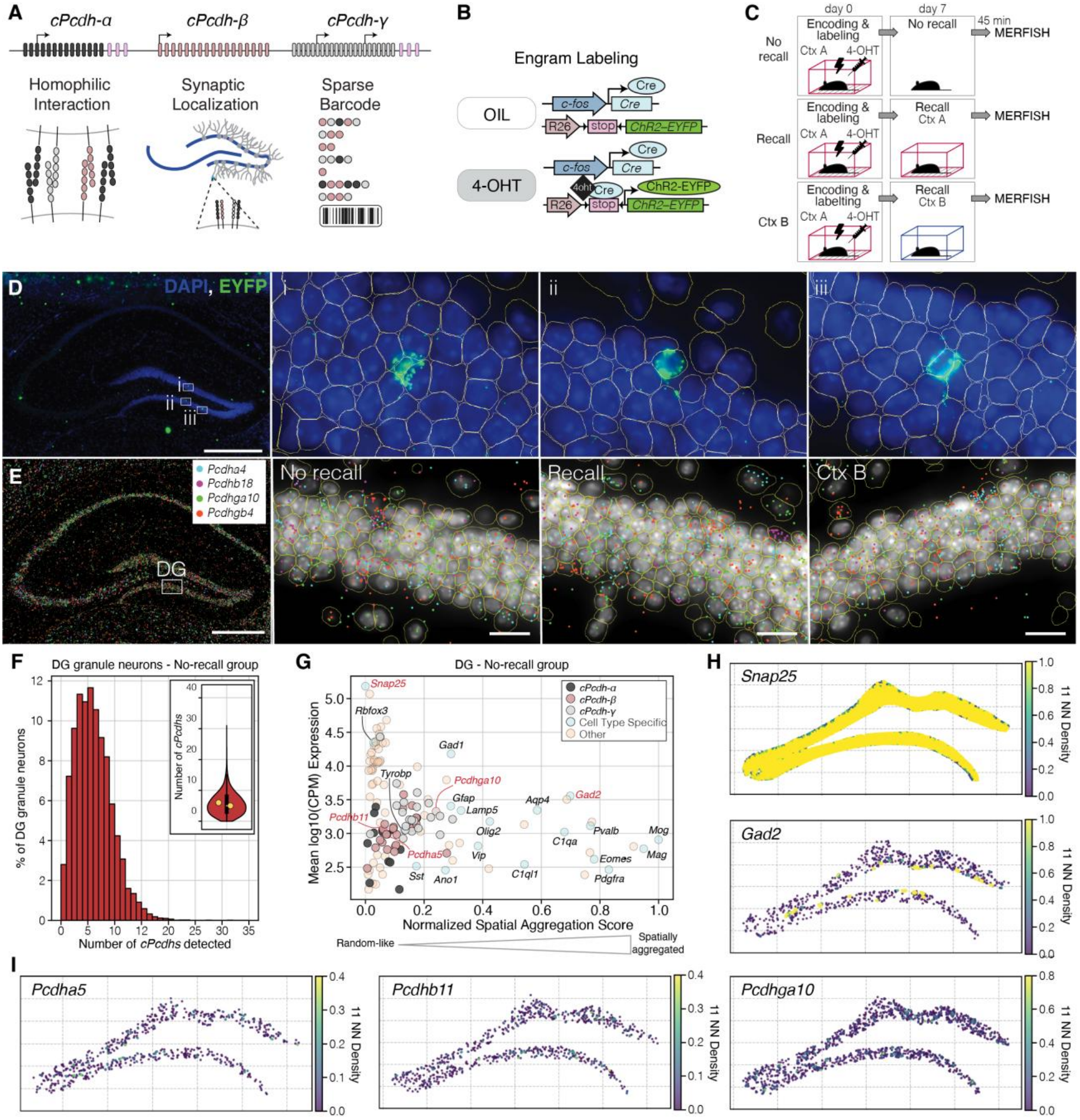
Sparse hippocampal expression of clustered protocadherins. (**A**) Upper row, clustered protocadherins (*cPcdhs*) genomic organization. Constant exons for the *cPcdh-α* and *-γ* isoforms are colored in pink. Lower row, cPcdhs-heteromers homophilic interaction and isoform profile determines a neuronal molecular barcode. (**B**) Genetic engram-labeling strategy in TRAP2-Ai32 mice. (**C**) Experimental timeline. Engrams associated with fear conditioning in context A (Ctx A) were labeled. Seven days later, mice underwent no recall, recall in Ctx A, or exposure to a distinct context B (Ctx B), followed by MERFISH 45 min later (**D** and **E**) Representative MERSCOPE images from a no-recall TRAP2–Ai32 mouse showing engram-labeled (EYFP+) cells counterstained with DAPI (D) and the dentate gyrus (DG) expression of four *cPcdhs* across experimental groups (E). The lower power magnification panel in E is from the no-recall animal, with the insert indicating the area shown at higher power magnification. Segmented cells are shown in yellow in the magnified views. Scale bars: 500 µm, 25 µm in magnified views. (**F**) Distribution of the number of *cPcdhs* detected per DG granule neuron in the no-recall group after applying a threshold of ≥3 transcripts per cell to define expression. Inset, violin plot of *cPcdhs* counts per cell, with individual points representing per-animal medians. The black internal box spans the interquartile range (IQR), the white line indicates the median, and whiskers extend to 1.5x IQR. (**G**) Normalized spatial aggregation score plotted against mean expression level (log_10_ CPM) for all MERSCOPE panel transcripts calculated for the DG of no-recall animals. (**H,I**) Representative spatial distributions of selected transcripts in the DG of no-recall animals, colored by local nearest-neighbor (NN) density (11 NN, 4 µm radius, see methods) illustrating low, intermediate and high spatial aggregation.

It is unclear whether the cPcdh molecular diversity that allows neural circuit assembly during development is a static developmental blueprint or an activity-regulated plastic mechanism that dynamically drives synaptic connectivity in the adult brain, therefore influencing the plasticity mechanism of memory function. Further, tools were lacking to accurately and precisely characterize and quantify *cPcdhs* profiles in the mammalian brain.

To investigate the role of cPcdhs on engram formation and memory function, we designed an experimental pipeline that allowed us for the first time to characterize the expression profile of all *cPcdhs* in the hippocampus at single-cell resolution. By doing so, we identified an activity-associated enrichment of *cPcdh-γ* isoforms in neurons. Finally, we evaluated if this enrichment influenced memory formation and function, demonstrating that alteration of the cPcdhs profile of neurons impacts engram allocation, engram reactivation, and memory recall.

## Results

### Clustered protocadherin isoforms are sparsely and dynamically expressed in the hippocampus

Using a custom MERFISH spatial transcriptomic panel (table S1) designed (MERSCOPE platform) to independently detect each of the 58 *cPcdh* isoforms, we mapped their expression across the adult hippocampus. TRAP2-Ai32 transgenic mice, expressing a tamoxifen-inducible recombinase (Cre-ERT2) under the promoter of the immediate early gene, *c-fos* (TRAP2, (*32*) and a Cre-dependent channelrhodopsin-2/EYFP (Ai32, (*33*) (Fig. 1B) were trained by contextual fear conditioning and brains were then processed for MERFISH (Fig. 1, C to E and fig. S1). *cPcdhs* showed sparse expression in the hippocampus, with individual *cPcdhs* detected in a limited number of DG granule and CA3 and CA1 pyramidal cells (Fig. 1, E and F, and fig. S2A and B). Our data also revealed regional differences in *cPcdhs* expression pattern, with fewer *cPcdh* isoforms detected in DG granule cells than in CA1 and CA3 pyramidal cells (fig. S2C). In the DG granule cell layer, the exceptionally high nuclear density made reliable assignment of individual transcripts to segmented cells challenging (Fig. 1, D and E). We therefore implemented a segmentation-independent spatial analysis based directly on transcript coordinates. For each gene, this analysis quantified the extent to which transcript detections formed local spatial aggregates, relative to abundance-matched pseudo-random distributions and across cell-scale distances (Fig. 1, G–I and fig. S2D; see methods). *cPcdhs* showed intermediate spatial aggregation scores, exceeding that of broadly expressed pan-neuronal markers (such as *Snap25* and *Rbfox3*) but remaining below spatially restricted cell-type markers (such as *Mog*, *Gad2*, *Vip*). This pattern, particularly evident for *cPcdh-γ* isoforms, is consistent with sparse and stochastic expression across subsets of DG granule neurons rather than uniform expression throughout the population. Due to the low number of recovered engram cells (Fig. 1D and fig. S1E), sparse *cPcdhs* expression pattern, and cell segmentation challenges inherent to spatial transcriptomics in densely packed regions (Fig. 1D) (*34–36*), engram-specific *cPcdhs* expression pattern and their dynamics following memory encoding in this dataset, could not be quantified by this method.

Accordingly, we used single-nucleus RNA-sequencing to resolve *cPcdh* expression at the level of individual hippocampal engram and non-engram nuclei. Engram nuclei encoding a contextual fear conditioning memory (Context A) were tagged in TRAP2 mice crossed with the INTACT reporter mice (expressing a Cre-dependent nuclear Sun1-Gfp-c-Myc reporter, (*37*)-Fig. 2A). Hippocampal nuclei were isolated from animals with a steady state long-term engram (no-recall group), from animals after memory recall in the conditioned Context A (recall group), or exposure to an unconditioned control context (Context B group) (Fig. 2B). Engram nuclei were then enriched ∼40-fold by FACS (see methods) and processed for single-nucleus RNA-seq with CITE-seq-based (Cellular Indexing of Transcriptomes and Epitopes by Sequencing) detection of c-Myc-tagged engram nuclei (Methods). In total, we recovered 53,909 high quality nuclei covering all cell types from the subregions of the hippocampal and retrohippocampal areas across nine highly reproducible samples from the three experimental groups (Fig. 2, C and D, fig. S3, fig. S4, table S2). The identification of engram nuclei through the CITE-seq data (fig. S5A) confirmed that engram cells are almost exclusively found in neurons, with approximately 97% of engram nuclei assigned to neuronal populations (Fig. 2D, fig. S5, B and C) and CITE-seq detection of engram nuclei did not impair snRNA-seq quality data (fig. S5D). Finally, we performed targeted pulldown of *cPcdh* transcripts (see methods) to increase *cPcdh* read depth and improve detection sensitivity. The number of *cPcdh* isoforms detected per nucleus varied across hippocampal cell populations, with neuronal populations generally exhibiting greater *cPcdh* diversity than non-neuronal populations and a progressive decrease across the oligodendrocyte lineage from OPCs to mature ODCs (fig. S6A). Consistent with a sparse expression pattern, only a subset of *cPcdh* isoforms was detected in each DG granule neuron (median 2.0, range, 0-11, Fig. 2E) and other CA1 (median 3.0, range, 0-14) and CA3 (median 3.0, 0-13) pyramidal neurons (fig. S6B), highlighting the combinatorial and heterogeneous expression of *cPcdhs* (fig. S7). Interestingly, we detected fewer *cPcdh* isoforms per DG granule cell than per CA1 or CA3 pyramidal neuron (fig. S8A), confirming the MERFISH data. In addition, the relative abundance of each isoform was consistent across individuals (Fig. 2F and fig. S6C) and experimental groups (fig. S8B) but varied depending on cell identity (Fig. 2F, fig. S6C and fig. S8B). For example, compared to CA1 pyramidal neurons, the *cPcdh* profile of DG granule nuclei was enriched for *Pcdhb9* but underrepresented in *Pcdhga2*. Importantly, in the absence of memory recall (no-recall group), no differences were observed between engram and non-engram nuclei in DG, CA1, or CA3 principal neurons, with respect to the number of *cPcdhs* expressed per nucleus (Fig. 2G and fig. S9A) or the profile of the isoforms expressed (Fig. 2H, and fig. S9B). Altogether, these data suggest that individual cells display diverse and apparently stochastic cPcdh expression patterns, whereas the overall distribution of *cPcdhs* in the hippocampal area is not random but rather tightly controlled in a cell-type and/or region specific manner, and that there is no engram-specific *cPcdh* code.

**Figure 2.**
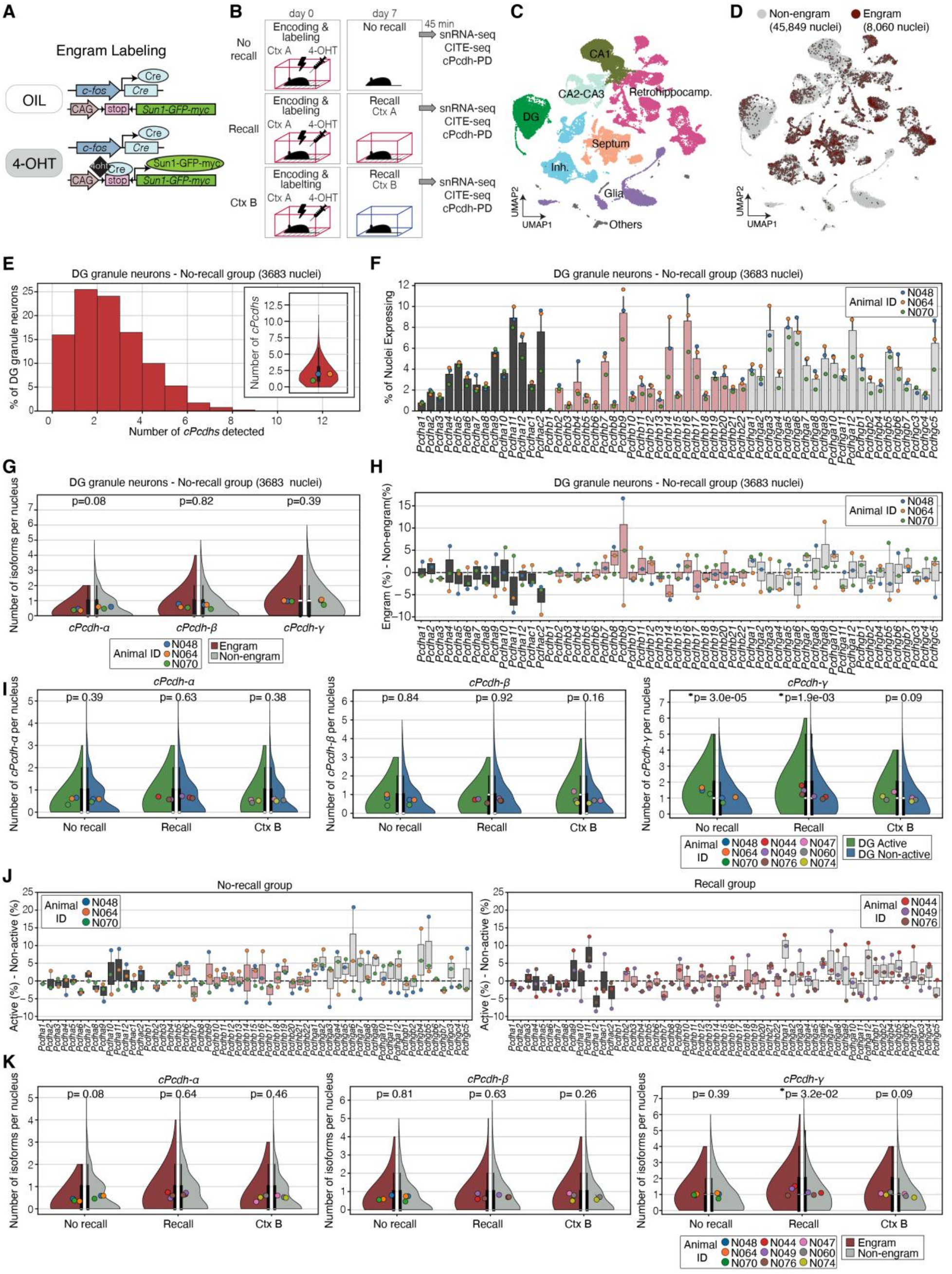
Increased *cPcdh-γ* isoforms detected in recently activated neurons. (**A**) Genetic engram-labeling strategy in TRAP2-INTACT mice. (**B**) Experimental timeline. Engrams associated with fear conditioning in Ctx A were labeled. Seven days later, mice underwent no recall, recall in Ctx A, or exposure to a distinct Ctx B, followed by single-nucleus RNA-seq with CITE-seq-based detection of engram nuclei and targeted pulldown of *cPcdhs* transcripts to increase *cPcdhs* read depth. (**C** and **D**) UMAP of filtered snRNA-seq data colored by broad cell-types (C) and engram status (D). (**E**) Distribution of the number of *cPcdhs* detected per DG granule cell nucleus in the no-recall group. Inset, violin plot of *cPcdhs* counts per nucleus, with individual points representing per-animal medians. (**F**) Proportion of DG granule nuclei expressing each *cPcdh* isoform. (**G**) Number of *cPcdh-α*, ***-****β* and ***-****γ*, per DG granule cell nucleus from the no-recall group, colored by engram status. (**H**) Difference in the proportion of engram and non-engram DG granule cell nuclei expressing each *cPcdh* isoform in the no-recall condition. (**I**) Number of *cPcdh*-*α,* **-***β and* **-***γ* isoforms per DG granule cell nucleus across groups and by activity status. (**J**) Difference in *cPcdh* isoform expression proportions between active and non-active DG granule nuclei for no-recall and recall groups. (**K**) Distribution of *cPcdh-α*, ***-****β* and ***-****γ*, in DG granule engram and non-engram nuclei from all experimental groups. For all plots, individual points represent per animal median (E), mean (G, I, K) or raw (F, H, J) values colored by animal. Boxes span the interquartile range (IQR). White (E, G, I, K) and black (H, J) horizontal lines indicate group median. Whiskers extend to 1.5x IQR (E, G-K) or 95% confidence interval (F). Statistical comparisons between engram and non-engram (G,K), or between active and non-active (I) nuclei used Mann-Whitney U tests on all nuclei. * p<0.05; ** p<0.01; ns, not significant.

We next sought to investigate whether *cPcdhs* expression was dynamic and correlated with neuronal activity. For this, we focused on the DG and identified recently activated DG nuclei by combining fine Leiden clustering and Gene Set Enrichment Analysis (GSEA) of genes being up- and down-regulated in activated (c-Fos+) DG neurons (*38*) (fig. S10, A to C). Consistent with engram reactivation following exposure to the conditioned context, the proportion of recently activated engram nuclei tended to increase in the recall group compared with context B and no-recall groups, without reaching statistical significance (fig. S10D). In this context, we detected a higher number of *cPcdh-γ* isoforms in recently activated DG granule nuclei from recall and no-recall groups, without finding any change in *cPcdh-α* and *-β* isoforms (Fig. 2I). Consistent with our observations in engram nuclei, we did not observe any *cPcdhs* specific code in recently activated DG granule nuclei (Fig. 2J and fig. S10E). Consistent with this activity-associated increase, we detected a higher number of *cPcdh-γ* isoforms per DG engram nucleus than in non-engram nuclei specifically in the recall group, when engram neurons were reactivated by memory recall (Fig. 2K).

To determine whether the observed enrichment in *cPcdhs* was simply a consequence of neuronal activation, we profiled hippocampal *cPcdhs* expression levels following artificially induced neuronal activation by kainic acid (fig. S11). Kainic acid administration did not increase *cPcdh* isoforms expression, suggesting that this dynamic and enriched pattern is not a downstream effect of neuronal activation, but may instead play a role in its upstream regulation.

### Refined identity of isoforms determines neuronal activation and engram allocation

Engram allocation, defined as the recruitment of neurons into an engram during memory encoding, depends on neuronal activation (*39*). Moreover, in vitro studies have shown that classical protocadherin Pcdh19 regulates immediate early gene expression (*40*). Therefore, we hypothesized that enrichment of *cPcdh-γ* isoforms contributes to this process. To test this possibility, we selectively depleted the entire *cPcdh-γ* cluster in hippocampal excitatory neurons by injecting CaMKII-Cre AAVs into the DG or CA1 of *Pcdhg-Flox* mice (*41*) (Fig. 3A). After confirming the successful knockout of *cPcdh-γ* isoforms by RNAscope (fig. S12), we investigated the effect of their absence on engram formation by labeling engrams associated with a contextual fear conditioning memory in both KO and control mice (Fig. 3, B and C). In the absence of *cPcdh-γ* isoforms at the time of learning, we observed an approximately 3.4- (DG) and 3.7- (CA1) fold increase in the size of the newly formed engram, that were similarly reactivated (Fig. 3, D to F). We then explored the behavioral correlates of these enlarged engrams. First, we showed that a contextual fear-conditioning memory encoded in absence of c*Pcdh-γ* isoforms was naturally recalled at levels comparable to controls upon re-exposure to the conditioned context (Fig. 3G). In addition, we demonstrated that memory specificity, assessed with a contextual discrimination index, was preserved in *cPcdh-γ* KO animals (fig. S13). However, when optogenetically activated, these enlarged engrams elicited lower levels of freezing than control engrams (Fig. 3G) suggesting altered functional coupling of engram cells despite achieving proper memory function.

**Figure 3.**
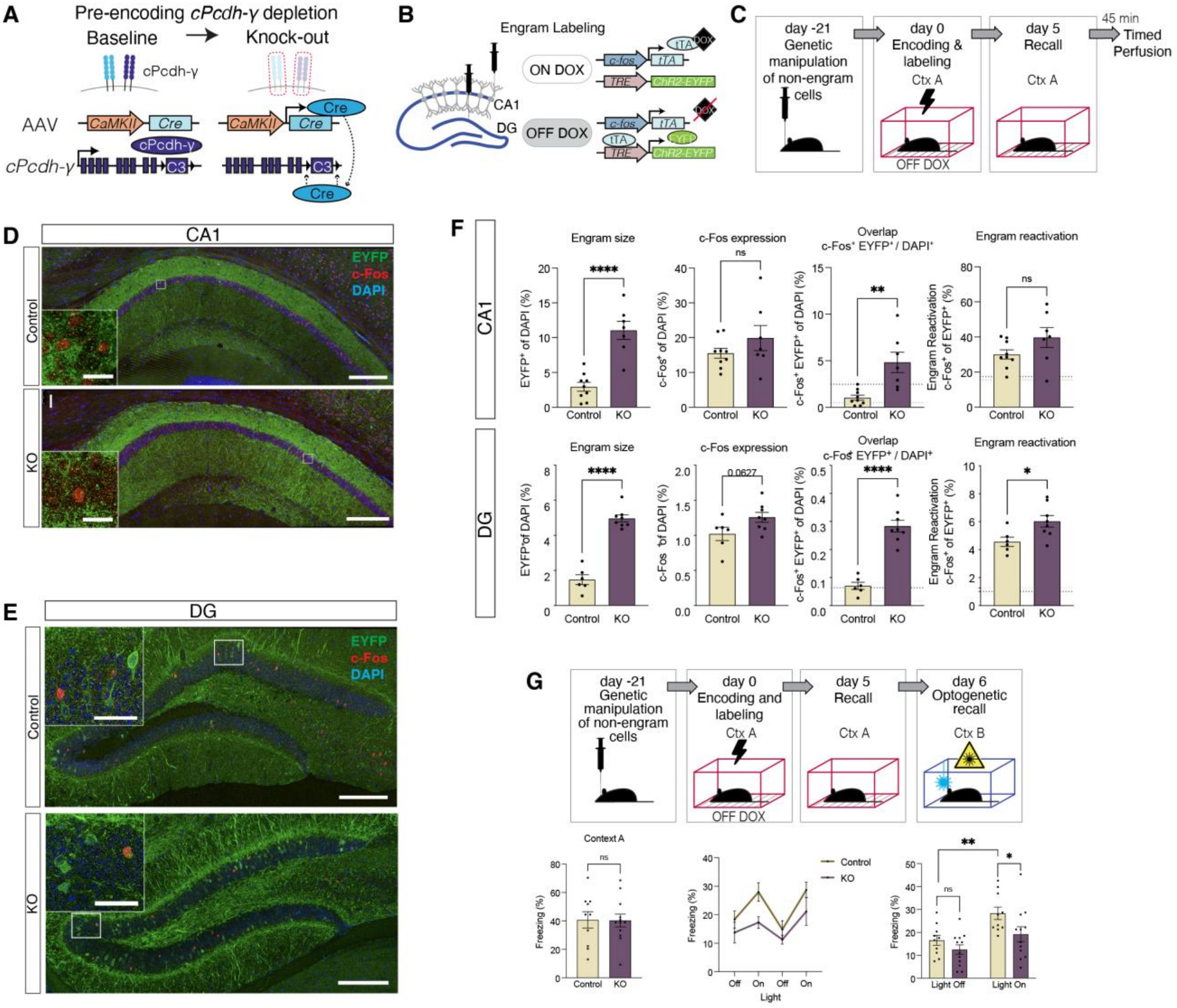
Refined identity of isoforms determines engram size and activity. (**A**) Genetic strategy to deplete *cPcdh***-***γ* in DG or CA1 pyramidal cells, targeting constant exon C3. (**B**) Genetic strategy to label engram cells in DG or CA1. (**C**) Experimental timeline. (**D** and **E**). Representative images of CA1 (D) and DG (E) stained for EYFP (engram cells, in green), c-Fos (in red) and DAPI (in blue). Scale bars: CA1, 250 µm; CA1 inset, 25 µm; DG, 200 µm; DG inset, 50 µm. (**F**) Engram size, c-Fos expression and reactivation analysis. (**G**) Upper row, experimental timeline for optogenetic reactivation of engram cells. Lower row, memory recall induced by natural cues and light, as represented by animal freezing. Data presented as mean ± SEM. n = 6 - 9. Student’s *t-*test (F; G, left). Two-way repeated measures ANOVA, Sidak’s post-hoc (G, right). * p<0.05; ** p<0.01; **** p<0.0001; ns, not significant.

To further confirm that *cPcdh* isoform enrichment determines engram allocation, we artificially overexpressed 3 random *cPcdh* isoforms (*Pcdha2*, *Pcdhb15*, and *Pcdhgb4*) in a random sparse population of hippocampal cells and assessed their recruitment to a new engram (Fig. 4). Following validation of somatic and synaptic localization of the tagged *cPcdhs* in the hippocampus (fig. S14), low titer *cPcdh* constructs were co-injected with a CaMKII-Cre driver to sparsely transduce DG and CA1 principal neurons (Fig. 4, A and B), while simultaneously delivering the c-Fos-tTA/TRE-RFP engram-labeling AAVs (Fig. 4, C and D). During contextual fear conditioning, neurons expressing an enriched *cPcdh* isoforms profile were preferentially recruited into the engram, with approximately half of the engram (6.76% out of 13.83% of DG cells) allocated to *cPcdh*-overexpressing neurons (Fig. 4, E and F). Notably, this manipulation did not affect engram size, overall hippocampal activity, or engram reactivation during memory recall (Fig. 4G). Similarly, memory recollection and contextual specificity were unchanged (fig. S15), suggesting that this manipulation selectively affects engram allocation, rather than general neuronal function.

**Figure 4.**
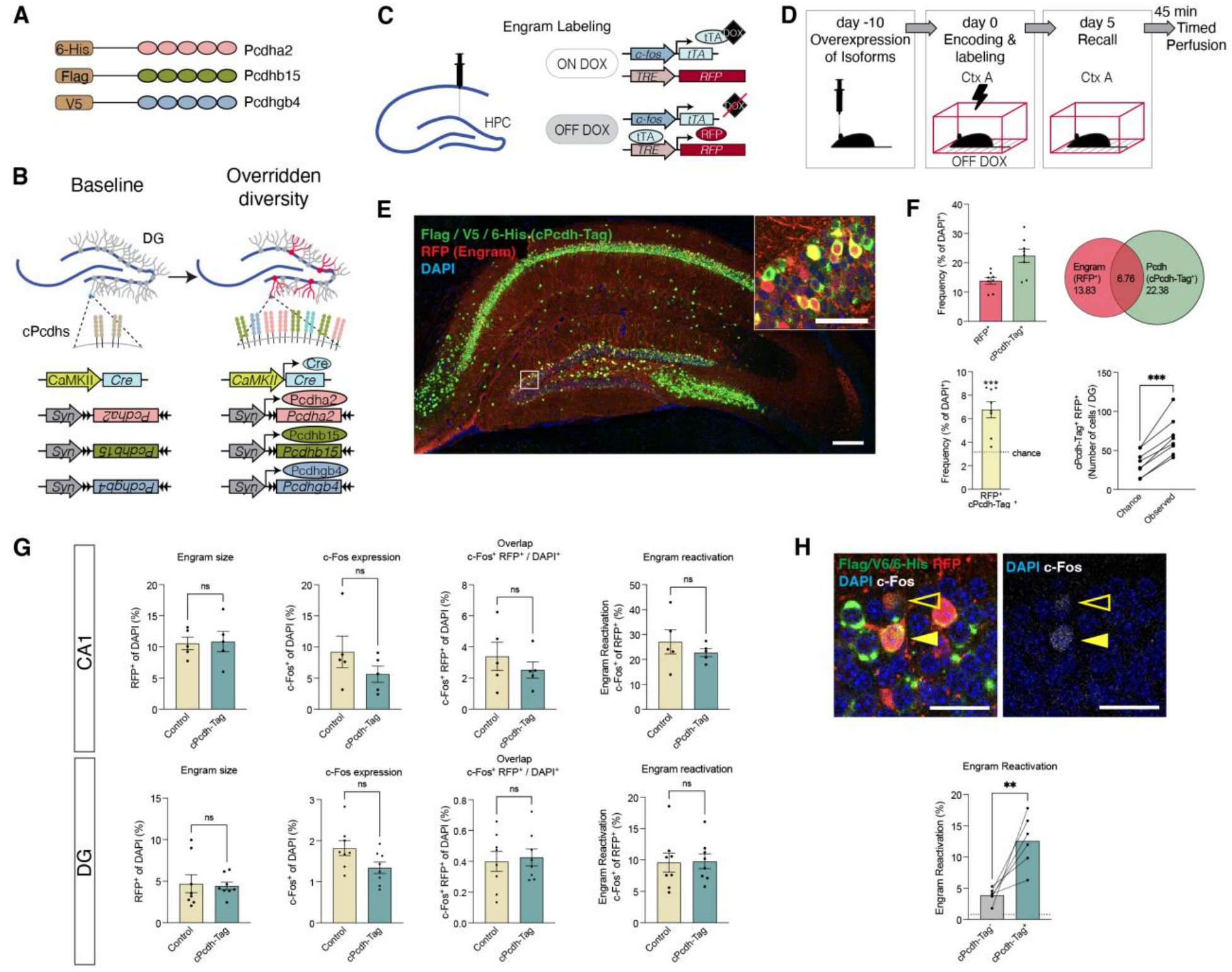
Refined identity of isoforms determines engram allocation. (**A**) *Pcdha2, Pcdhb15*, and *Pcdhgb4-*tagged isoforms. (**B**) Genetic strategy for Cre-dependent overexpression of *Pcdha2*, *Pcdhb15* and *Pcdhgb4* in hippocampal excitatory cells. (**C**) Genetic strategy to label engram cells in the hippocampus. (**D**) Experimental timeline. (**E**) Representative image of overexpressed tagged cPcdh isoforms (cPcdh-Tag, green) in hippocampal engram (RFP+) and non-engram (RFP-) cells. Scale bars: 200 µm; inset, 50 µm. (**F**) Quantification of engram (RFP+), cPcdh-overexpressing (cPcdh-Tag+) and double-positive (RFP+/cPcdh-Tag+) cells. Observed and expected (chance) frequencies of double-positive cells. (**G**) Analysis of engram size, c-Fos expression and engram reactivation in the control and cPcdh-Tag groups (cPcdh isoforms overexpression). (**H**) Quantification of reactivated (c-Fos+, white) engram cells (RFP+, red) that overexpressed (cPcdh-Tag+, green, yellow arrowhead) or not (cPcdh-Tag-, non-filled yellow arrowhead) a cPcdh-tagged isoform. Scale bar: 25 µm. Data presented as mean ± SEM. n = 8 (F); n = 5 - 8 (G); n = 6 (H). Paired Student’s *t-*test (F, H). Student’s *t-*test (G). * p < 0.05; ** p < 0.01; **** p < 0.0001; ns, not significant.

Together, the above loss of function and gain of function results demonstrate that c*Pcdh-γ* are required for proper engram formation and function, and that enrichment of *cPcdhs* profile in hippocampal neurons biases their recruitment into engrams.

### Isoform modulation is necessary for engram reactivation and memory recall

We next asked whether this enrichment also plays a role in engram reactivation and memory expression. To investigate the functional role of this engram-specific *cPcdhs* enrichment, we analyzed engram reactivation after artificial enrichment of *cPcdh* isoforms in a random population of DG cells (Fig. 4, A and B). We found that the subset of engram cells with an enriched *cPcdhs* profile exhibited higher reactivation rates than those lacking artificial *cPcdhs* overexpression (Fig. 4H).

Finally, to test whether engram-specific enrichment in *cPcdhs* drives engram reactivation, we depleted *cPcdh-γ isoforms* specifically in engram cells using TRAP1-Pcdhg-Flox mice (*42*) trained for contextual fear conditioning and injected with the c-Fos-tTA/TRE-ChR2-EYFP engram labeling AAVs (Fig. 5, A and B). After validating that *cPcdh-γ* depletion was engram cell-specific (fig. S16), we found that animals lacking *cPcdh-γ* isoforms in engram cells showed impaired memory recall (Fig. 5C). This effect was accompanied by a deficit in engram reactivation, with no changes in engram size or overall hippocampal activity (Fig. 5, D and E). Notably, optogenetic reactivation was still able to elicit freezing to control levels (Fig. 5C, right), suggesting that the deficit arises from impaired recall rather than storage failure.

**Figure 5.**
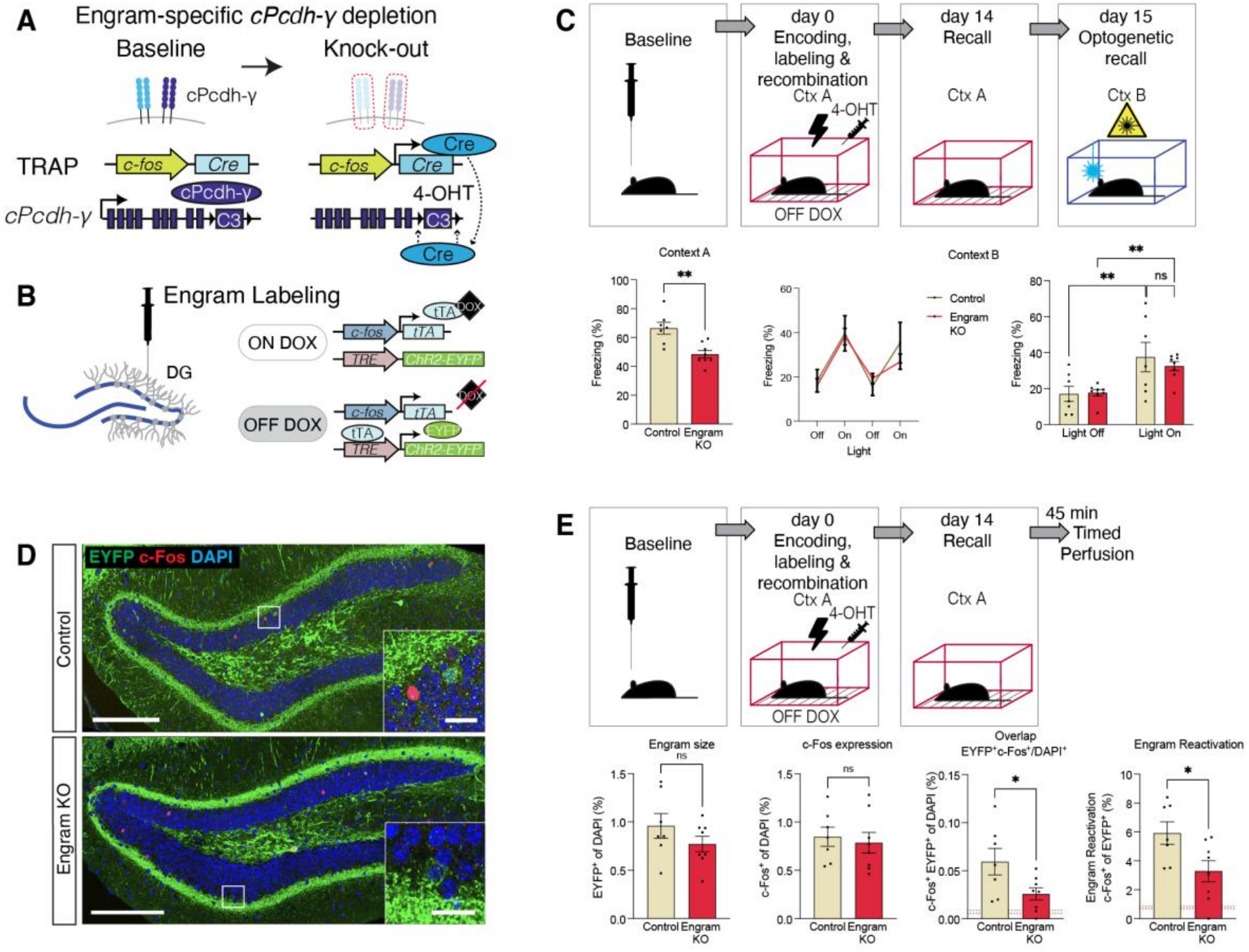
Isoform modulation is necessary for engram reactivation and memory recall. **(A)** Genetic strategy to deplete *cPcdh***-***γ* isoforms in engram cells. (**B**) Genetic strategy to label engram cells. (**C**) Upper row, experimental timeline. lower row, memory recall induced by natural cues and light, as assessed by animal freezing. (**D**) Representative images of the DG from control and knockout mice stained for EYFP (green), c-Fos (red) and DAPI (blue). Scale bars: 200 µm; inset, 25 µm. (**E**) Engram size, c-Fos expression and reactivation analysis. Experimental timeline (upper row), quantification (lower row). Data presented as mean ± SEM. n = 7 - 8 (C, E). Student’s *t-*test (C, left; E). Two-way repeated measures ANOVA, Sidak’s post-hoc (C, right). * p < 0.05; ** p < 0.01; ns, not significant.

## Discussion

Despite their critical importance, the molecular and cellular mechanisms that establish selective connectivity between engram cells and thereby support memory function remain poorly understood. Our findings identify *cPcdh* diversity as a dynamic molecular system used by hippocampal engram neurons to modulate memory allocation and reactivation. Although *cPcdh* expression was activity dependent, sparse, and heterogeneous across individual neurons, we found no evidence for a *cPcdh* profile that distinguished engram from non-engram cells. Instead, *cPcdh-γ* diversity was selectively increased in recently activated neurons and in engram neurons following memory recall. Complementary gain- and loss-of-function experiments further demonstrated that altering *cPcdh* diversity affects neuronal allocation to an engram, subsequent engram reactivation, and memory recall. Together, these findings suggest that *cPcdh* diversity is not simply a static neuronal identity code established during development, but can represent a dynamic molecular state associated with the recruitment and reactivation of the engram.

Our functional experiments indicate that *cPcdh* diversity contributes to neuronal allocation during memory encoding. Depletion of the entire *cPcdh-γ* cluster from hippocampal excitatory neurons before learning increased engram size, suggesting that endogenous *cPcdh-γ* diversity normally constrains recruitment into the engram. This is consistent with previous work showing that loss of *cPcdh-β* diversity similarly increases the size of the engram measured by both c-Fos expression (*43*) and *in vivo* calcium imaging (*44*). Conversely, increasing *cPcdh* diversity through sparse expression of three additional isoforms preferentially biased those neurons toward engram allocation without increasing overall engram size or neuronal activity. Together, these complementary manipulations support a role for the *cPcdh* repertoire in influencing which neurons are recruited during engram formation.

The relationship between *cPcdh* diversity and memory extended beyond initial engram allocation. Engram neurons enriched in exogenous *cPcdh* isoforms were more likely to reactivate during recall, whereas selective depletion of *cPcdh-γ* from engram cells impaired both natural memory recall and engram reactivation. Importantly, direct optogenetic stimulation of these *cPcdh-γ*-depleted engrams remained sufficient to evoke freezing. This dissociation suggests that *cPcdh-γ* depletion does not abolish memory storage, but instead compromises the processes required for its natural recollection. These findings extend previous evidence linking *cPcdhs* to memory function in adult mice, including enhanced hippocampal-dependent fear learning following downregulation of the *cPcdh-α* cluster (*45*) and impaired short-term memory recall following loss of most *cPcdh-α* isoforms (*46*).

A key question raised by these findings is how *cPcdh* repertoires can be dynamically modulated in mature neurons. During development, differential promoter DNA methylation regulates stochastic *cPcdh* expression (*47*), with antisense long noncoding RNA transcription promoting local demethylation at selected *cPcdh-α* promoters (*48*). Promoter choice is also shaped by cohesin-mediated enhancer-promoter interactions (*49*), which are regulated by CCCTC-binding factor (CTCF) and WAPL (*27*, *50*). Whether these or related mechanisms are redeployed in adult neurons to modify *cPcdh* diversity in response to experience remains unknown. Notably, epigenetic plasticity has been proposed to provide a priming mechanism for neuronal recruitment into memory ensembles and has been functionally implicated in memory expression (*51–56*). It will therefore be important to determine whether activity-dependent changes in chromatin or epigenomic states contribute to the dynamic regulation of *cPcdhs* observed here in adults.

Neural Darwinism proposes that an internally generated diversity of neuronal and synaptic states provides a constantly changing repertoire of spare neuronal structures onto which a novel experience can be allocated through a process of enduring plasticity (*3*). Given the established role of cPcdhs in cell-surface recognition and neuronal wiring during neural development, an intriguing possibility is that activity-associated changes in *cPcdh* diversity modify the molecular compatibility of neurons. In this framework, *cPcdh* would act as a molecular code that enables a diversity of possible engram cell connectivity states. While there are still many open questions to understand how altered *cPcdh* repertoires modify synaptic connectivity between engram cells and how this translates into specific synapses being formed, this mechanism offers a new framework to explain and investigate engram connectivity. Our findings identify *cPcdh* diversity as a previously unrecognized dynamic determinant of engram allocation and reactivation, providing a potential molecular link between neuronal identity and the organization of engrams.

## Acknowledgments

We thank Tamara Boto, Esteban Urrieta, Mariia Yurova, and past and present members of the Ryan and Lister Labs for support and scientific discussion. We thank the Australian Cancer Research Foundation Centre for Advanced Cancer Genomics and Genomics WA for the use of the 10x Genomics Chromium X for library preparation and the use of the NovaSeq6000 for library sequencing. The authors acknowledge the use of Kaya, the High-Performance Computing facility at The University of Western Australia, and the technical assistance provided by the UWA IT - HPC team.

## Funding

This work was funded by the European Research Council (715968), the Irish Research Council (now Research Ireland) (GOIPD/2019-812), Science Foundation Ireland (now Research Ireland) (15/YI/3187), and the US National Institutes of Health (1R01NS121316). C.O.S.L. was also supported by Grant RYC2023-043114-I by MICIU/AEI/10.13039/501100011033, by ESF+, by Proyecto PID2024-160629OA-I100 funded by MICIU/AEI/10.13039/501100011033 and by FEDER - UE and by EXP-R2C-2025-017529 /University of Jaén. O.C. was supported by Western Australian Future Health Research and Innovation Fund Near Miss Awards (MeritAwards19-20/3, WANMA2021/1 and WANMA/IG2021/1), a Harry Perkins Institute Safe Harbour Fellowship and a National Health and Medical Research Council Ideas Grant (2029278). C.A.H. was supported by a Harry Perkins Institute Safe Harbour Fellowship and a National Health and Medical Research Council (NHMRC) Ideas Grant (2030321). R.L. was supported by an NHMRC Investigator Grant (GNT2035042).

## Author contributions

C.O.S.L., R.L., and T.J.R. conceived the study and designed experiments. C.O.S.L. performed and analyzed all non-transcriptomic experiments, and collected samples for the MERFISH experiments. O.C. performed sample collection and library preparation for the snRNA-seq experiments, and contributed to data annotation, analytical strategy and interpretation of the single-cell and spatial transcriptomic data. C.A.H. developed and implemented computational pipelines and performed downstream bioinformatic analyses for all the spatial and single-cell transcriptomic data. D.P. performed library sequencing. J.K.L. provided FACS technical support. G.G.B. performed qPCR experiment. L.C.M. assisted with experimental procedures. C.O.S.L., O.C., and C.A.H prepared all figures. C.O.S.L., O.C., C.A.H., R.L., and T.J.R. interpreted the findings and wrote the manuscript. R.L. and T.J.R. supervised the project.

## Competing interests

The authors declare no competing interests.

## Data, code, and materials availability

The raw single-nucleus RNA sequencing (snRNA-seq) data, raw cell-by-gene count matrices, and final annotated AnnData object have been deposited in GEO under accession GSE354206. The raw MERSCOPE transcript detection data and final annotated AnnData object have also been deposited in GEO under accession GSE354197. The MERSCOPE visualization files (.vzg), which can be opened with Vizgen’s MERSCOPE Visualizer, have been deposited in Zenodo. All datasets will be made publicly available upon publication. The code used to reproduce the results reported in this study is available on GitHub (https://github.com/ListerLab/pcdh-engram).

## Materials and Methods

### Animals

The experimental subjects employed in this study were male mice aged 7 to 14 weeks from the following strains: C57BL6/J (Charles River, Ozgene), TRAP2 (JAX stock #030323, (*32*), backcrossed for > 10 generations to C57BL/6J), *Pcdh-γ^fcon3^* (JAX stock #012644, (*41*)), INTACT (JAX stock #030952, (*37*), Ai32 (JAX stock #024109, (*33*), TRAP1 (JAX stock #021882, (*42*). The animal room was maintained at a consistent temperature of 22°C, and a 12-hour light/dark cycle was established, with all experimental steps conducted during the light phase. Mice were housed in groups of two to five in cages equipped with a tunnel, with free access to food and water. The care and behavioral experiments involving the mice adhered to the guidelines provided by the Animal Ethics Committee of Trinity College Dublin, the Health Products Regulatory Authority of Ireland, the European Directive 2010/63/EU, the Australian Code for the Care and Use of Animals for Scientific Purposes of the National Health and Medical Research Council (NHMRC) and the Animal Ethics Committee of the Harry Perkins Institute of Medical Research (AE245b and AE297).

### Stereotaxic surgeries

Mice were anesthetized (avertin, 500 mg/kg) and head-fixed onto the stereotactic frame. Bilateral craniotomies were performed on each animal with an electric drill at appropriate injection coordinates (0.5 mm diameter drill, WPI). The viral mix was delivered using a 10 μL Hamilton syringe (701LT; Hamilton) and a microsyringe pump (UMP3; WPI) at 60 nL/min. Cocktail AAV volumes injected and injection coordinates with respect to Bregma were as follows: CA1, 300nL, anteroposterior (AP) -2.0, mediolateral (ML) ±1.3, dorsoventral (DV) -1.5; DG, 300nL, AP -2.0, ML ± 1.3, DV -2; HPC, 325nL, AP -2.0, ML ±1.3, DV -1.8. AAVs used were: Fig. 3, fig. S13, AAV_9_-c-fos-tTa (1:10, gift from S. Tonegawa), AAV_9_-TRE-ChR2-EYFP (4:10, gift from S. Tonegawa), AAV_9_-CaMKII-Cre (5:10, Addgene viral prep #105558-AAV9; RRID; Addgene: 105558, gift from James M. Wilson, for KO group; PBS for control group); Fig. 4, fig. S14, fig. S15, AAV_9_-c-fos-tTa (1:10), AAV_9_-TRE-RFP (1:10, gift from S. Tonegawa), AAV_9_-CaMKII-Cre (5:10), AAV_9_-DIO-Pcdha2-6His (1.25:10, Origene-AAV-DIO backbone), AAV_9_-DIO-Pcdhb15-Flag (1.25:10, Origene; AAV-DIO backbone), AAV_9_-DIO-Pcdhgb4-V5 (1.25:10, Origene; AAV-DIO backbone), AAV_9_-EF1a-DIO-hChR2-EYFP (1:2, Addgene viral prep # 20298-AAV9; RRID; Addgene:20298, gift from Karl Deisseroth, for control group); Fig. 5, AAV_9_-c-fos-tTa (1:10), AAV_9_-TRE-ChR2-EYFP (9:10); fig. S16, AAV_9_-c-fos-tTa (1:10), AAV_9_-TRE-RFP (2.5:10), AAV_9_-CaMKIIa-hChR2-EYFP (0.75:10, Addgene viral prep #26969-AAV9; RRID; Addgene:26969, gift from Karl Deisseroth). All the AAVs, except when otherwise stated, were packed by Charles River Laboratories into a titer of at least 10^13^ GC/mL. Additionally, in optogenetic experiments, two fiber implants (200 µm core diameter, Doric lenses) were affixed to the stereotaxic adapter and carefully lowered into the brain above the viral injection site: CA1, Fig. 3, AP -2.0, ML ±1.3, DV -1.3; DG, Fig. 5, AP -2, ML ±1.3, DV -1.9. Implants were securely adhered using adhesive (C&B Metabond) and dental cement (Dentalon plus, Kulzer). Mice were administered analgesia (meloxicam, 1.5 mg/kg, intraperitoneally) during the following two days, and allowed a recovery period of 10 days prior to the commencement of any behavioral procedures.

### Engram labeling

To label engrams, we used both doxycycline (DOX)-dependent (*57*) and tamoxifen-dependent (*32*) strategies. In DOX-dependent strategies, mice were maintained on DOX-enriched food (40 mg/kg, Datesand) from at least 24 h prior to surgery and throughout the experimental protocol, except during the labeling window. DOX was removed from the diet for 36 hours prior to the target experience to allow the labeling of activated engram cells. Immediately after the experience, mice were returned to the DOX-containing diet. To label engrams or induce gene depletion in tamoxifen-dependent strategies, 4-hydroxytamoxifen (4-OHT, Santa Cruz #sc-3542, Sigma #H6278) was freshly prepared in oil (mixture of sunflower seed oil and castor oil, 4:1, Sigma #S5007 and #259853) and administered through intraperitoneal injection (50 mg/kg) after the experience.

### Behavior

For the snRNA-seq experiments, Context A was a 27 x 32 x 41 cm arena (Ugo Basile) with grid floor, black and white striped walls, scented with benzaldehyde (0.25 % in 70 % Ethanol, Sigma #B1334) and illuminated at 40 lux. Context B was a half-cylindrical chamber (26-cm diameter) without a grid floor, with square-patterned walls, scented with acetic acid (1 % in H_2_O, Sigma #A6283) and illuminated at 60 lux. For all other experiments, Context A was a 31 x 24 x 21 cm arena (Med Associates) equipped with a removable grid floor (3.2 mm diameter), opaque triangular inset ceiling, scented with benzaldehyde (0.25 % in 70 % Ethanol), and illuminated with maximum white light intensity. Context B was a 40 x 20 x 30 cm arena with a gray floor and gray walls. Context C resulted from adding cat-eyed patterned cued walls and dimming lights to minimum to context A. Context Pseudo-C resulted from adding cat-eyed patterned cued walls to Context B. Two Discrimination Indexes (DI) were calculated: DI (I) = A / (A +B) (*58*) and DI (II) = (A – B) / (A+B) (*44*). Each of the contexts was located in a different behavioral room, and mice were brought into the room in a transportation box. To habituate mice to the experimenter and the transportation box, mice were handled for 5 minutes per animal and habituated to the transportation box once a day during at least 3 days prior to any behavioral protocol. Timelines for the behavioral protocols are specified in the schematics included in figures. During training, mice underwent a contextual fear conditioning training paradigm, in which they were allowed to explore the arena for 3 minutes, after which they were presented with 3 foot shocks (2 s, 0.75 mA) spaced by intervals of 1 min. During recall sessions, mice were allowed to explore the arena for 3 minutes. Kainic acid (20 mg/kg, Santa Cruz #sc-269283, dissolved in H_2_O) was injected via intraperitoneal injection. Optogenetic activation was achieved with a 450 nm diode fiber light source (Doric Lenses). Light was bilaterally delivered (CA1: 4 Hz, 6-9 mW; DG: 20 Hz, 6-9 mW) during 3 minute episodes initiated at time 3 min and time 9 min. The session was 12 min long.

### Spatial Transcriptomics

Sample collection and processing. Engram-labeled TRAP2-Ai32 mice were sacrificed by cervical dislocation 45 min after the corresponding experimental manipulation (memory recall, context B exposure, or no-recall control period). Brains were extracted and embedded in OCT and frozen in dry-ice cooled isopentane. Eighteen 10-µm thick coronal brain sections at the level of the dorsal hippocampus were collected onto pre-warmed MERSCOPE slides. Each slide contained six sections: two bilateral sections from each of three animals, with one animal per behavioral group. Sections were fixed with 4 %PFA at 37 °C for 15 min, washed with PBS, sealed in 70 % Ethanol and shipped to Vizgen (following manufacturer’s instruction) for MERSCOPE processing. A custom MERFISH gene panel targeting all 58 clustered protocadherin isoforms was designed by Vizgen using their proprietary probe-design pipeline. Gene symbols and Ensembl mouse gene IDs (ENSMUSG IDs) provided to Vizgen for panel design are listed in table S1. Probe sequences and detailed design parameters were not provided to the authors. In addition to the MERSCOPE panel, a sequential detection of EYFP was performed to enable identification of engram cells. Cells were segmented by Vizgen using Cellpose. Engram cell IDs were manually extracted under MERSCOPE Visualizer software as per EYFP signal. Only properly segmented cells (see Fig. 1D) were kept as engram cells.

### Spatial Transcriptomics Data Processing and Analysis

Of the 18 sections, 4 were excluded due to tissue processing artifacts (fig. S17 and table S3). The transcript count matrices from segmented cells across the remaining 14 sections were combined into a single AnnData object (v0.11.4) and processed using *Scanpy* (*59*). Unless otherwise noted, default parameters were used for all analyses. Vizgen “Blank” controls were not considered and highly expressed Snap25 was removed. Cells located outside the hippocampus and those with fewer than 25 transcripts were removed.

Unique molecular identifiers (UMI) were normalized by total counts per cell, scaled to the median total UMIs, and natural log plus one transformed. Data dimensions were reduced via principal component analysis (PCA) to components explaining 50 % of the variance. A neighborhood graph was constructed using *Scanpy neighbors* function with 20 neighbors on the reduced components, and a 2-dimensional t-distributed Stochastic Neighbor Embedding (t-SNE) was generated (*60*). Clusters were generated via *Scanpy* Leiden clustering at a resolution of 1.

Regional *cPcdhs* expression was compared by spatially classifying cells by anatomical region and selecting Leiden clusters representing DG granule and CA1 and CA3 pyramidal neurons (fig. S1). Leiden clusters [0, 3, 4, 10], [6, 11], and [5, 7] were selected for DG, CA1, and CA3 principal neurons, respectively. The full UMI count matrix was used to calculate the number of *cPcdh* isoforms expressed per cell, where any isoform with UMI > 0 was counted as expressed (fig. S2C right panel). To account for potential segmentation artifacts in densely packed regions and low-level background signal inherent to spatial transcriptomic measurements, we also applied a more stringent threshold and recalculated isoforms detection excluding detections with fewer than 3 UMIs (Fig. 1F, fig. S2B and fig. S2C left panel)). This threshold was empirically selected based on *cPcdhs* expression observed in less densely packed cortical regions, where segmentation boundaries are more reliably resolved.

### DG Spatial Transcript Aggregation

Given the cell segmentation challenges inherent to spatial transcriptomics in densely packed regions, transcript spatial aggregation in the DG was quantified independently of cell segmentation. Of the 18 sections, four were excluded due to poor tissue sectioning or freezing artifacts. The remaining 14 sections were separated by hemisphere, resulting in 28 DG samples. Ten samples were subsequently excluded due to local Snap25 signal drop out, potentially due to optical saturation during MERSCOPE acquisition (fig. S17 table S3). The remaining 18 DG samples were each processed and analyzed independently.

For each sample, transcripts were loaded into an AnnData object with UMIs as observations and their spatial coordinates (x, y) as features. To quantify spatial organization, we estimated local transcript density for each transcript. Explicit pairwise distance calculations across all transcripts were computationally prohibitive due to quadratic scaling in memory and runtime with the number of transcripts. To address this, a k-nearest neighbor (kNN) graph (k=11) was constructed using *Scanpy*. k=11 was selected after testing k=5–50, where results were largely consistent but higher k values reduced sensitivity when k approached total transcript counts for sparsely expressed genes.

For each transcript, local density at radius r was defined as the fraction of its k nearest neighbors located within Euclidean distance r. Radii of 2, 4, 6, and 8 μm were evaluated (fig. S18, A to D), spanning the approximate DG cell radius (4–6 μm). While the mean NN density increased monotonically with radius for all genes, the dispersion of local densities across transcripts differed depending on spatial organization (fig. S18, E and F). Genes exhibiting spatial clustering showed increased variability in local density at smaller radii, whereas more uniformly distributed genes exhibited lower variability across radii. However, highly expressed genes inherently produce higher local densities and greater variance regardless of spatial organization, confounding the interpretation of density distributions (fig. S18, G to J).

To separate spatial organization from expression level effects, we generated pseudo-random controls matched for transcript abundance. Pseudo-genes were constructed by sampling from a pool of broadly expressed transcripts (Snap25, Actr2, Cdc42, Rac1; fig. S17). For each query gene, an equal number of transcript coordinates were randomly selected. Sampling probability was inversely weighted by local density, such that transcripts in low-density regions were preferentially sampled. Sampling density was estimated from a k-NN (k=11) graph, with sampling probability defined as the proportion of NNs outside a 2 μm radius. This procedure generated spatial patterns approximating uniform distributions while preserving transcript count (fig. S18, C to J).

For each gene and each radius r, we computed the standard deviation (SD) of local NN density across transcripts. The same calculation was performed for five independently generated pseudo-random controls. For each radius, we calculated the absolute difference between the observed SD and the mean pseudo-random SD (fig. S18, K and L). These differences were then averaged across radii and min-max scaled from 0 to 1 across all genes to yield a single spatial aggregation score per gene, where low scores indicate spatial distributions consistent with abundance-matched random expectation, whereas higher scores reflect structured spatial specificity.

### Single-nucleus RNA-seq

#### Nuclei isolation and libraries preparation

Animals were euthanized by cervical dislocation 45 min after the end of the recall session in the conditioned Context A (recall group), or after exposure to the Context B (Ctx B group). Control (no recall) animals were collected directly from their home cage in parallel with experimental animals. Brains were rapidly extracted and the bilateral hippocampi were dissected on ice, snap-frozen in liquid nitrogen and stored at -80 °C until processing. For nuclei isolation, samples were first thawed on ice and dissociated in 500 µl of lysis buffer (10 mM Tris-HCL, 3 mM MgCl2, 10 mM NaCl, 0.005% NP-40) by trituration through a glass Pasteur pipette, washed with 5 ml of 1% BSA in 1 x DPBS, filtered through a 30 µm strainer (Miltenyi Biotec #130-110-915), spun down (300 x g, 5 min) in a swinging-bucket centrifuge and resuspended in 100 µl of nuclei suspension buffer (NSB: 1x DPBS, 2% BSA, 0.01% Tween-20, 1 mM DTT). To allow for the detection of engram nuclei by CITE-seq, nuclei were stained according to the NEAT-seq protocol (*61*) with a barcoded anti-c-Myc-tag antibody (Biolegend #626802, custom Totalseq-C conjugation). Briefly, nuclei were blocked for 15 min by adding 2 µL of TruStain FcX PLUS (Biolegend, #156603) and 1 µl of a 100 mg/ml mixture of random 30-mers (IDT) and then incubated for 30 min on a rotating wheel with the anti-c-Myc-tag antibody (1:33) preincubated with single-stranded DNA binding protein (Promega #M3011). Nuclei were then washed three times with NSB buffer (300 x g, 3 min spin downs) and finally resuspended in 300 µl of NSB buffer supplemented with 7-AAD (1:2000, Thermofisher #A1310). To enrich for engram nuclei, a BD FACSAria II (85 µm nozzle, 45psi) was used to sort 11,000 7-AAD+ nuclei (single-cell mode) together with 2,500 7-AAD+/GFP+ nuclei (yield mode). Finally, all the sorted nuclei were loaded onto the 10x Genomics Chromium Chip K (10x Genomics #2000182) according to manufacturer’s guidelines (10X Genomics, CG000330) to generate single-nucleus 5’ gene expression libraries and their associated antibody derived surface protein libraries. All steps before loading the nuclei onto the Chromium chip were performed at 4°C and all buffers contained 0.2 U/µl of Ribolock RNAse inhibitor (Thermofisher #EO0381).

To maximize coverage of *cPcdh* transcripts, we performed targeted hybridization capture of the snRNA-seq gene expression library fragments mapping to the 5′ ends of *cPcdhs* genes using a custom probe panel (Twist Bioscience), following the manufacturer’s “Twist Target Enrichment Standard Hybridization v1 protocol”.

#### Sequencing

All libraries were sequenced as paired-end reads on a NovaSeq 6000 platform according to 10x Genomics guidelines. Targeted sequencing depths were 150 million reads for the gene expression libraries, 15 million reads for the antibody-derived tag libraries, and 9 million reads for the *cPcdh* capture libraries.

#### Sequence Alignment and UMI counting

A custom reference genome was built from the GRCm39 genome assembly and GENCODE vM33 annotation using *cellranger mkref* according to 10x Genomics guidelines. The INTACT construct was added to both the genome FASTA and GTF files, and the two long non-coding *cPcdh* transcripts (*Pcdhgb1* and *Pcdhgb4*) were removed to enable accurate assignments of reads to *Pcdhga4* and *Pcdhgb4*, respectively. As *Pcdhgb8* is annotated as a polymorphic pseudogene in the mouse reference genome, it was not represented in the filtered gene annotation. Consequently, snRNA-seq-based *cPcdh* expression analyses included 57 genes (14 *cPcdh-α*, 22 *cPcdh-β*, and 21 *cPcdh-γ*).

Gene expression and antibody-derived tag libraries were processed together using *cellranger count* with the *--include-introns=true option*, enabling alignment, filtering, barcode assignment and UMI counting. These data were then used for quality control, nuclei filtering, clustering and cell-type identification.

For the analysis of *cPcdhs* expression, the targeted *cPcdhs* capture libraries were first aligned to the same custom reference using *cellranger count* with *--include-introns=true*. Reads mapping to the *cPcdh-α*, -*β* and -*γ* clusters (chr18:36,927,000-37,637,000 and chr18:37,646,000-37,842,000) were extracted using *cellranger bamtofastq*, merged with the FASTQ files from the gene expression library, and the combined dataset was reprocessed with *cellranger count* with *--include-introns true*. This integrated dataset was used to quantify *cPcdh* expression patterns in engram and non-engram nuclei.

All alignment quality-control metrics are provided in table S2.

#### Nuclei and gene quality control

Filtered gene-by-cell count matrices derived from the standard 10x gene expression libraries for each sample (i.e., excluding the combined gene expression + targeted *cPcdh* capture dataset) were combined into a *Scanpy*AnnData object for processing and filtering. Genes detected in fewer than 5 nuclei across all samples were removed. Potential doublets were identified and removed using *DoubletDetection* (*62*) applied to each sample individually. On a per-sample basis, nuclei with gene counts <3 median absolute deviations (MADs) below the median or <250 total genes were removed. Nuclei with ribosomal or mitochondrial gene percentages >20 % or >3 MADs above the median were also removed. The highly expressed Malat1 gene and all ribosomal and mitochondrial genes were excluded from downstream analysis. Finally, nuclei with <500 total UMIs were removed, and genes with <5 total nuclei counts were removed a second time.

#### Antibody-Derived Tag (ADT) counts for engram nuclei identification

Engram-positive nuclei were identified from log normalized c-Myc antibody-derived tag (ADT) counts. Inspection of the count distribution revealed a distinct separation between background and signal populations (fig. S5A). Nuclei with log_10_(1+ADT counts) >2 were classified as engram-positive, while those below this threshold were classified as engram-negative.

#### Data processing for dimension reduction and whole tissue clustering

Four thousand highly variable genes (HVGs) were selected from raw UMI counts using *Scanpy*’s *highly_variable_genes* function with *flavor=“seurat_v3”*. The count matrix was normalized by total counts per cell, scaled to the median total UMI count, and natural log plus one transformed. Data dimensions were reduced via PCA to the number of components explaining 50 % of the variance. A neighborhood graph was constructed using *Scanpy*’s *neighbors* function with 20 neighbors on the PCA-reduced components, and a 2-dimensional Uniform Manifold Approximation and Projection (UMAP) embedding was generated (*63*) . Initial clustering was performed using Leiden clustering at resolution 1.0 (*64*) . Inspection of this initial clustering revealed a cluster of nuclei with anomalously low UMI counts, which was determined to be poor quality and removed. A more stringent UMI threshold of <1000 total UMIs was then applied. Following re-filtering, the same normalization and preprocessing steps were repeated, yielding 57 final Leiden clusters, which were subsequently annotated by cell-type identity (fig. S3A). Post clustering, UMI counts from the targeted cPcdh hybridization capture libraries were summed with counts from the 10x 5’ gene expression libraries per nucleus to generate a combined count matrix on which subsequent cPcdh analyses were performed.

#### Identification of Active DG neurons

Whole tissue Leiden clusters representing DG granule cells were selected (fig. S3A). From raw UMI counts, the same normalization and preprocessing steps used for whole tissue clustering were repeated using 2,500 HVGs instead of 4,000 HVGs.

To identify optimal clustering, Leiden clustering was performed 100 times at resolution 2.0. For each run, a binary adjacency matrix was constructed where matrix elements equal 1 if two nuclei were assigned to the same cluster and 0 otherwise. A co-association matrix was then generated by averaging these binary adjacency matrices across all 100 runs. To select the most representative clustering, each individual binary adjacency matrix was element-wise multiplied by the co-association matrix, and choosing the iteration that maximized the sum, representing the clustering most consistent with the consensus pattern (fig. S10A).

Leiden clusters were pseudo-bulked by summing UMI counts across all nuclei within each cluster. DEGs for each cluster were identified by comparing it against the combined pseudo-bulk of all other DG clusters using *pyDESeq2* (*65*); adjusted p < 0.05). Gene set enrichment analysis (GSEA) was performed to assess similarity between cluster DEGs and an active DG granule cell reference dataset. The reference dataset consisted of DEGs identified from c-Fos+ vs. c-Fos- FAC sorted DG granule nuclei collected 1 hour post-stimulus (*38*). From this reference, genes with adjusted p < 0.05 were selected and divided into upregulated and downregulated gene sets with respect to c-Fos+ cells. GSEA was performed using *GSEApy*, separately comparing upregulated cluster DEGs against upregulated reference genes and downregulated cluster DEGs against downregulated reference genes (fig. S10B).

#### Histology and Imaging

Mice were intraperitoneally anesthetized (Sodium Pentobarbital, Eutanimal), transcardially perfused with phosphate buffered saline (PBS, Sigma) and paraformaldehyde (PFA-4% in PBS, Sigma). Brains were extracted and were postfixed by immersion in PFA-4% in PBS at RT overnight. 50 µm coronal brain slices were obtained with a Vibratome (Leica) and immunostained. For c-Fos overlap analysis, mice were perfused 45 min after behavior was finalized. Tissue was permeabilized in PBS-Triton 0.2%, blocked in Normal Goat Serum 10% - Triton 0.2% in PBS for 1 h at RT, shaking, and incubated with primary antibodies in blocking solution overnight at 4°C. After washes, tissue was incubated with secondary antibodies for 2 hours at RT. Tissue was further washed, incubated in DAPI (1:1000, Sigma #D9564) for 5 min, washed in PBS and mounted (Vectashield, Vector Laboratories). The primary antibodies used were: anti-c-Fos (1:1000, Synaptic Systems #226-008 and 1:1000, Synaptic Systems #226-009), anti-EGFP (1:1000, Invitrogen #A10262), anti-RFP (1:1000, Rockland #600-401-379), anti-V5 (1:1000, Invitrogen #R96025), anti-Flag (1:1000, Sigma #F1804) and anti-6His (1:1000, Thermofisher #MA1-21315). The secondary antibodies used were: anti-chicken AlexaFluor 488 (1:800, Invitrogen #A11039), anti-rabbit AlexaFluor 568 (1:800, Invitrogen #A11011), anti-mouse AlexaFluor 568 (1:800, Invitrogen #A11031) and anti-chicken AlexaFluor 647 (1:800, Abcam #ab150175). Single-molecule fluorescent *in situ* hybridization was performed using RNAscope. Tissue was cryoprotected by immersion in 10%, 20% and 30% sucrose in PBS overnight, embedded in OCT and sectioned into 10 µm thick coronal sections using a cryostat (Leica). RNAscope Multiplex Fluorescent V2 Assay (ACB) was performed according to manufacturer’s instructions using a probe against the constant region of *cPcdh-γ,* followed by sequential immunohistochemistry against RFP and EGFP to detect engram and granular cells, respectively.

Images were obtained using a Leica SP8 confocal microscope at 40X magnification. For cell counting, single plane images were obtained from 3-6 sections and counts were averaged per animal. Images were analyzed using ImageJ (NIH) and Photoshop (Adobe). The total number of engram cells, c-Fos^+^ cells and RNA puncta were manually counted per area, whereas the total number of DAPI-positive cells was extrapolated from the DAPI+ cell density measured in a representative subarea.

#### Subcellular Fractionation and Western Blotting

Animals were sacrificed by cervical dislocation, hippocampi were dissected and homogenized with a 0.5 mL Dounce homogenizer. Synaptosomes and cytosolic fraction were obtained with Syn-PER Synaptic Protein Extraction Reagent (ThermoScientific #87793) following manufacturer’s instructions. Samples were resolved by SDS-polyacrylamide gel electrophoresis using 12% acrylamide gel. Membranes were immunoblotted using the following primary antibodies: anti-V5 (1:1000, Invitrogen #R96025), anti-Flag (1:1000, Sigma #F1804) and anti-6His (1:1000, Thermofisher #MA1-21315), anti-Actin-b (1:1000, FisherScientific #16840085), anti-HRP (1:5000, PerkinElmer #NEFB812001EA, 1:5000, PerkinElmer #NEF822001EA).

### qPCR

Animals were sacrificed by cervical dislocation. Brain was quickly extracted in RNAse free conditions, immersed in RNAse free cold PBS (Invitrogen). Then the hippocampi were dissected under a microscope and immediately flash frozen in liquid nitrogen. Tissue was homogenized with a RNase-free glass 0.5mL Dounce homogenizer and RNA was extracted with Trizol following manufacturer’s instructions (Invitrogen). 500 ng of RNA were reverse-transcribed (Quantiscript, Qiagen) according to manufacturer’s instructions and qPCR was performed (iTaq Universal, Bio-Rad). The primers used were: *Pcdha3*, AGACAAACTGGTTGGAGACATT, TGCTCTTAGCGAGGCAGAGTA; *Pcdha4*, ATCTGATTCAAGGGACAGAGAGGAT, TGCTCTTAGCGAGGCAGAGTAG; *Pcdha5*, GGACCCAGCTCTACAGAGAAT, TGTGCATGCCTGCTCTTAGC; *Pcdha9*, GGGAATGGAAAGTCATTCTGTTG, GCTCTTAGCGAGGCAGAGTA; *Pcdhb3*, AGGTGTGTCTGACAGGAGATG, TGACTACAAAGCTGCTCCTACA; *Pcdhb5*, CCCAGAGCTACCAGTATGACA, TTCCCGTATCCTGAACCATTAGG; *Pcdhb9*, ACTGCAGGGATAGCTTTGTATTC, GGAGACATGCACAAGGTAGTT; *Pcdhb17*, ACCCTGTCCCAGAGCTACCA, AGAAGAATCGCCCATCAGACATA; *Pcdhgb1*, TCAGGATCTCCTGTGCGATGA, TCTCTGGGCTTGAGAGAAACG; *Pcdhga2*, CCTCTCAGCACCTCAGTCTTTAC, TTGAGAGAAACGCCAGTCAGT; *Pcdhga6*, TTTGCAAAGAGGAAGACTCTCTTGA, TCTCTGGGCTTGAGAGAAACG. *Gapdh* was amplified as a housekeeping gene with the following primers TGTGTCCGTCGTGGATCTGA and TGTCATCATACTTGGCAGGTTTCT.

Relative gene expression was calculated for each sample using the ΔCt method and normalized to *Gapdh*.

### Data analysis and statistics

Mice were randomly assigned to each experimental group in a cage-balanced way. Animals with mistargeted implants or viral injections were removed from the analysis. Freezing behavior was scored manually. The experimenter was blind to the experimental group and videos and images were analyzed in random order. For spatial and single-nucleus transcriptomics, all analyses were performed with python as per the method section. Mann-Whitney U tests (as per figure legends) were performed with *scipy*. For all other experiments, statistical analysis was conducted on Prism 9.0 (Graphpad software). Data are presented as mean ± SEM. Paired or unpaired t-test, standard one or two way ANOVA followed by Tukey’s post-hoc test, or two-way repeated-measures ANOVA followed by Sidak’s post-hoc test for multiple comparisons, as specified in figure legends. For qPCR assays, corrections for multiple comparisons were performed using the False Discovery Rate (FDR) approach via the two-stage step-up procedure of Benjamini, Krieger, and Yekutieli to determine *q*-values. Figures and schematics were prepared with Adobe Illustrator (Adobe).

## Notes

### Competing Interest Statement

The authors have declared no competing interest.

