## Supporting Information for "Stochastic clustered protocadherin diversity modulates engram formation and memory function"

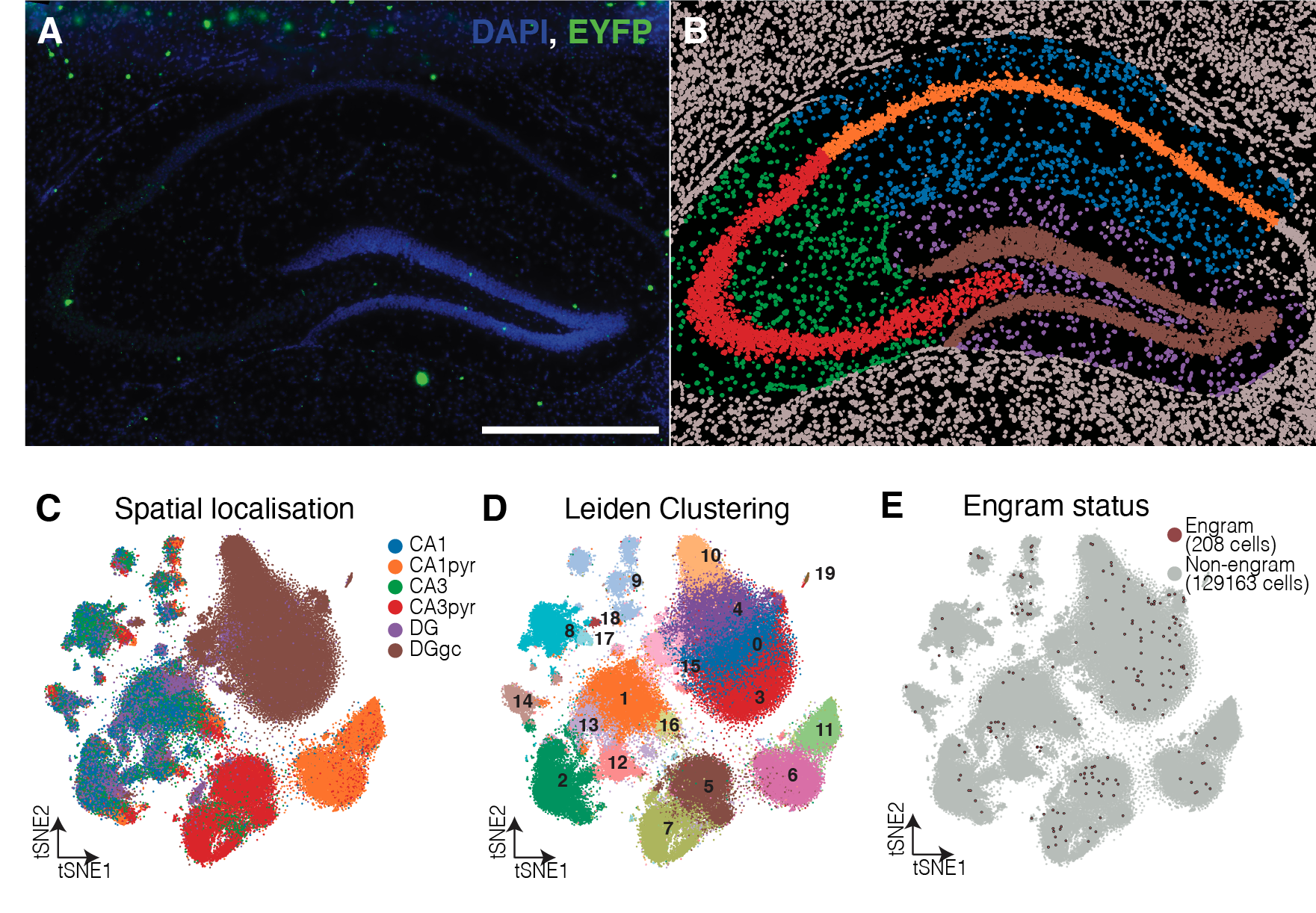

**fig. S1: Spatial delineation and clustering of hippocampal MERSCOPE data with unthresholded single-cell *cPcdhs* diversity.**

(**A**) Representative MERSCOPE images from a no-recall TRAP2–Ai32 mouse showing engram-labeled (EYFP+, green) cells counterstained with DAPI (blue) (same as Fig. 1D). Scale bars: 500 µm. (**B**) Manual delineation of hippocampal subregions in the MERSCOPE dataset. The DG granule cell layer and the CA1 and CA3 pyramidal layers were delineated from the non pyramidal layers. (**C** to **E**) tSNE embeddings of MERSCOPE single-cell transcriptomic data colored by manually extracted spatial localization (C), Leiden clustering (D), and engram status (E).

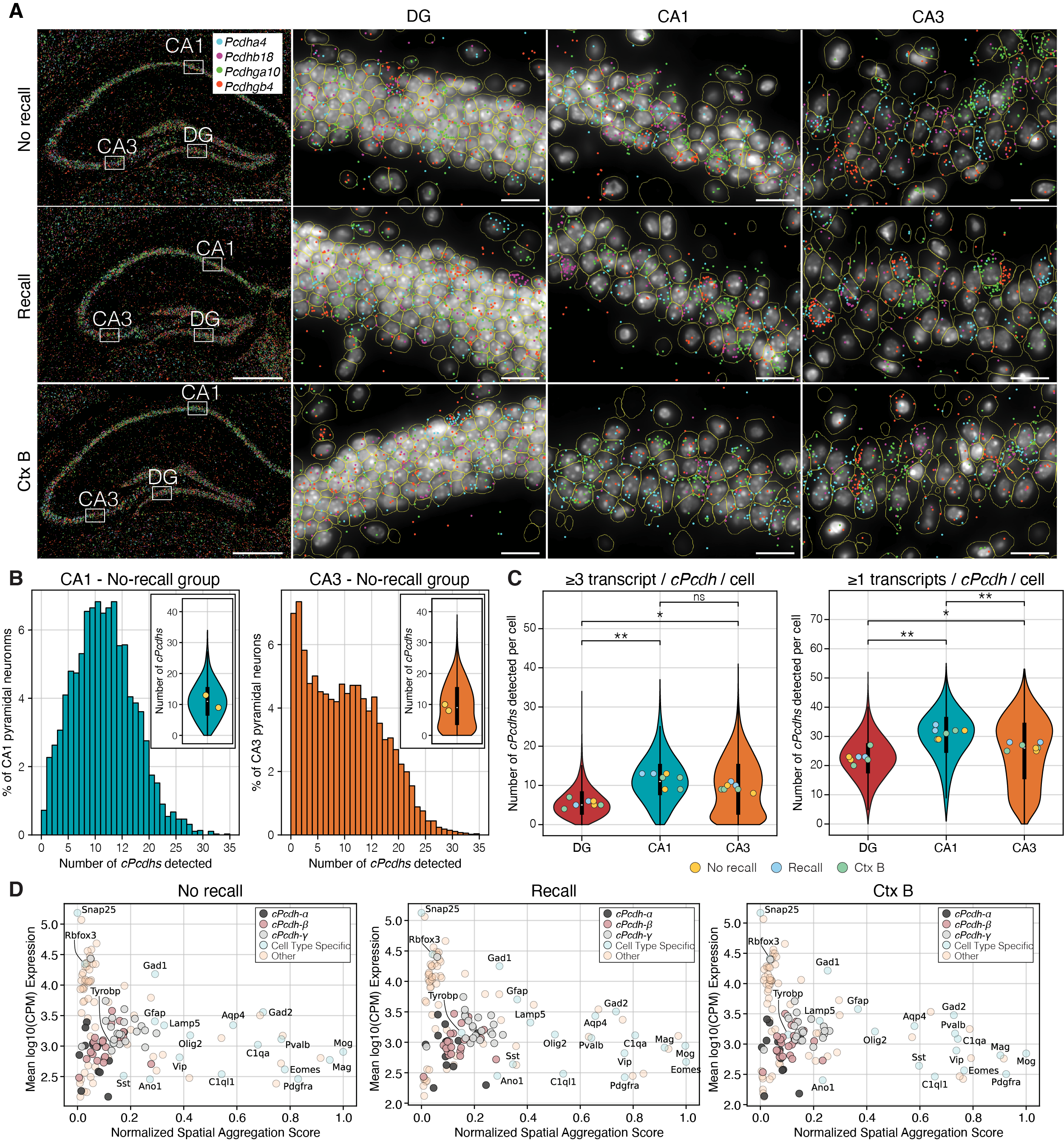

**fig. S2: Hippocampal expression of clustered protocadherins across all behavioral groups.**

(**A**) Representative MERSCOPE images from no-recall, recall, and context B TRAP2–Ai32 animals showing expression of four *cPcdhs*. Segmented cells are shown in yellow in the magnified views. Scale bars: 500 µm, 25 µm in magnified views. (**B**) Distribution of the number of *cPcdhs* detected per CA1 (left) and CA3 (right) pyramidal neuron in the no-recall group after applying a minimum threshold of ≥3 transcripts per cell to define expression. Insets, violin plot of *cPcdhs* counts per cell, with individual points representing per-animal medians. (**C**) Distribution of *cPcdh* isoforms detected per cell by MERSCOPE after applying a threshold of ≥3 (left) or ≥1 (right) transcripts to define expression, in DG, CA1, and CA3 principal cells, with individual points representing per-animal medians colored by experimental group. The black internal box spans the interquartile range (IQR), the white line indicates the median, and whiskers extend to 1.5x IQR. Pairwise comparisons performed on per-animal medians using Mann-Whitney U test with Bonferroni-adjusted p-values. *p<0.05; ** p<0.01; ns, not significant. (**D**) Normalized spatial aggregation score plotted against expression level (log_10_ CPM) for all MERSCOPE panel transcripts, including all *cPcdhs*, shown separately by behavioral groups.

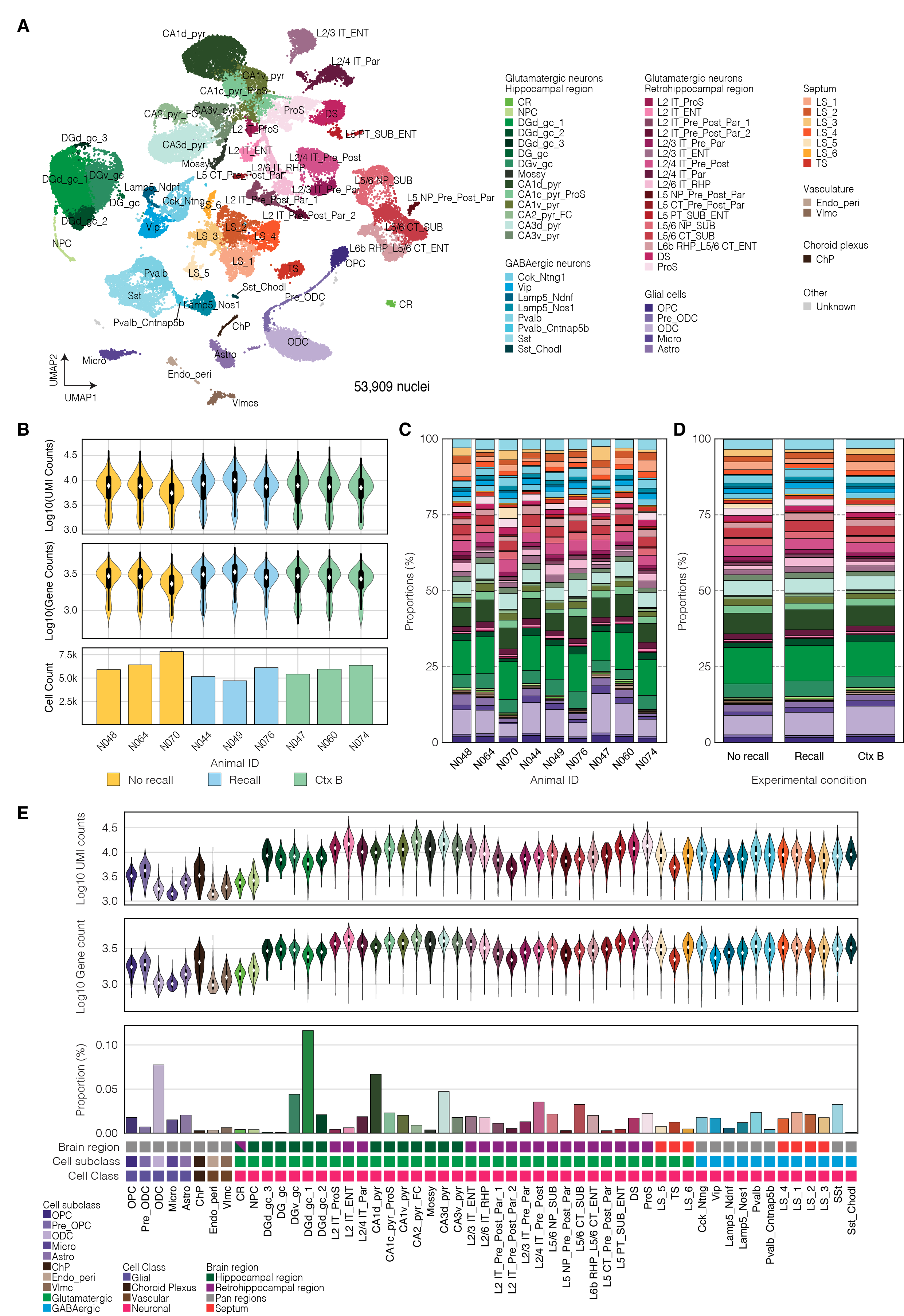

**fig. S3: Clustering and quality control of hippocampal snRNA-seq data**

(**A**) Uniform manifold approximation and projection (UMAP) of hippocampal formation cell-type clusters after quality control and filtering, colored by cluster. (**B**) Number of unique molecular identifiers (UMIs) per nucleus (top), genes detected per nucleus (middle), and nuclei per library (bottom) for all nine snRNA-seq libraries, colored by behavioral group (no recall, recall, context B). (**C**) Fraction of total nuclei assigned to each cluster in individual samples. (**D**) Fraction of total nuclei assigned to each cluster by behavioral group. (**E**) Number of UMIs per nucleus (first panel), genes detected per nucleus (second panel), and proportion of nuclei in each cluster (third panel) after quality control and filtering, colored by cluster ID. The fourth panel indicates the brain region, cell class and cell subclass annotations for each cluster.

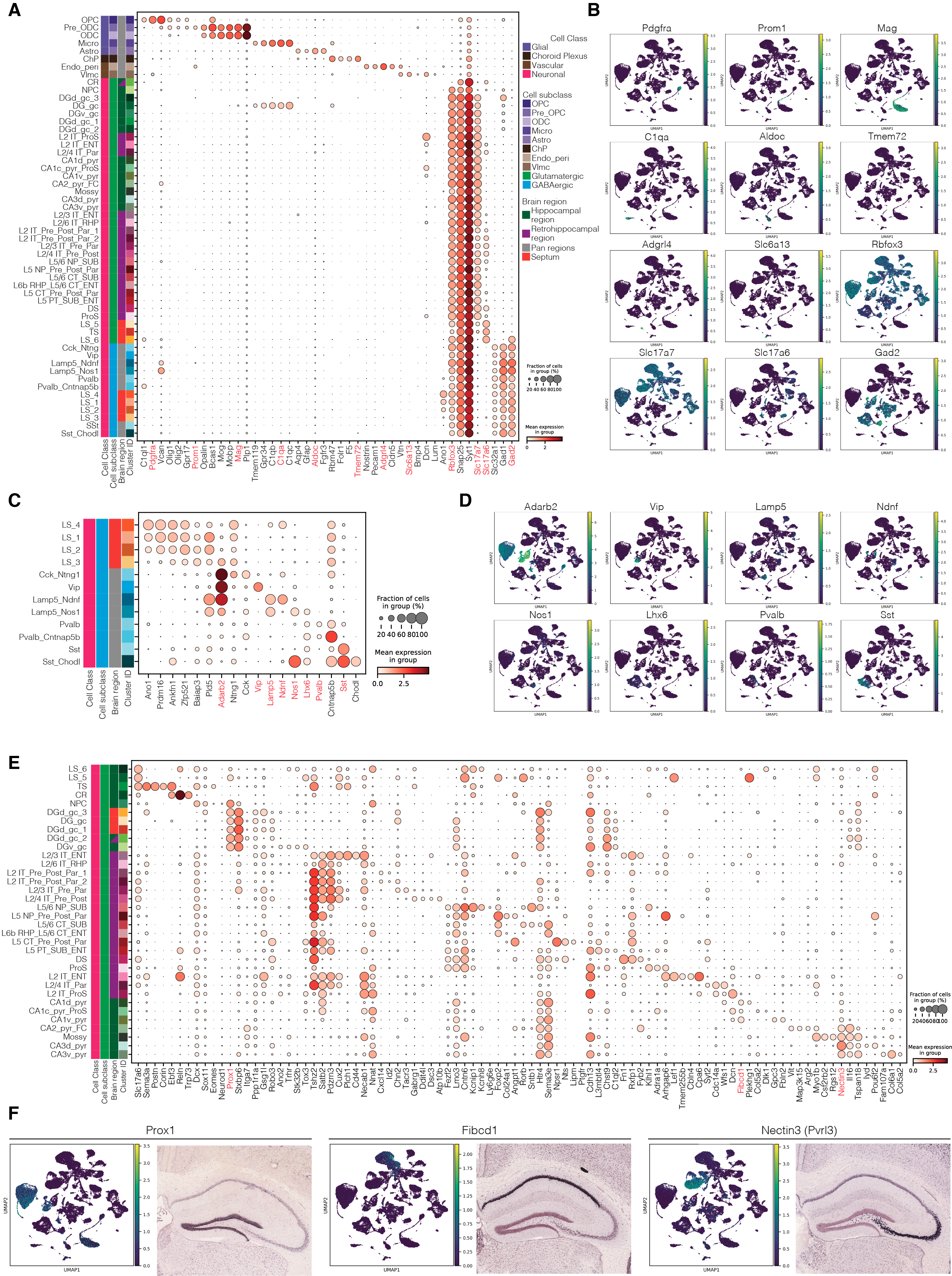

**fig. S4: Annotation of hippocampal snRNA-seq clusters**

(**A** and **B**) Dot plot showing median gene expression (color intensity) and fraction of expressing nuclei (dot size) across snRNA-seq clusters for marker genes used to annotate clusters by cell class and cell subclass (A). Gene names highlighted in red in panel A are shown in panel B as UMAP embeddings colored by gene expression level (B). (**C** and **D**) Dot plot showing median gene expression (color intensity) and fraction of expressing nuclei (dot size) for marker genes used to annotate inhibitory neurons (C). Genes highlighted in red in panel C are shown in panel D as UMAP embeddings colored by gene expression level (D). (**E** and **F**) Dot plot showing median gene expression (color intensity) and fraction of expressing nuclei (dot size) for marker genes used to annotate excitatory neurons (E). Genes highlighted in red in panel E are shown in panel F as UMAP embeddings colored by gene expression level (F). In addition, spatial expression patterns of these makers, assessed by *in situ* hybridization (Allen Brain Atlas), identify the dentate gyrus (DG) granule cell layer (*Prox1*), CA1 pyramidal layer (*Fibcd1*) and CA3 pyramidal layer (*Nectin3*).

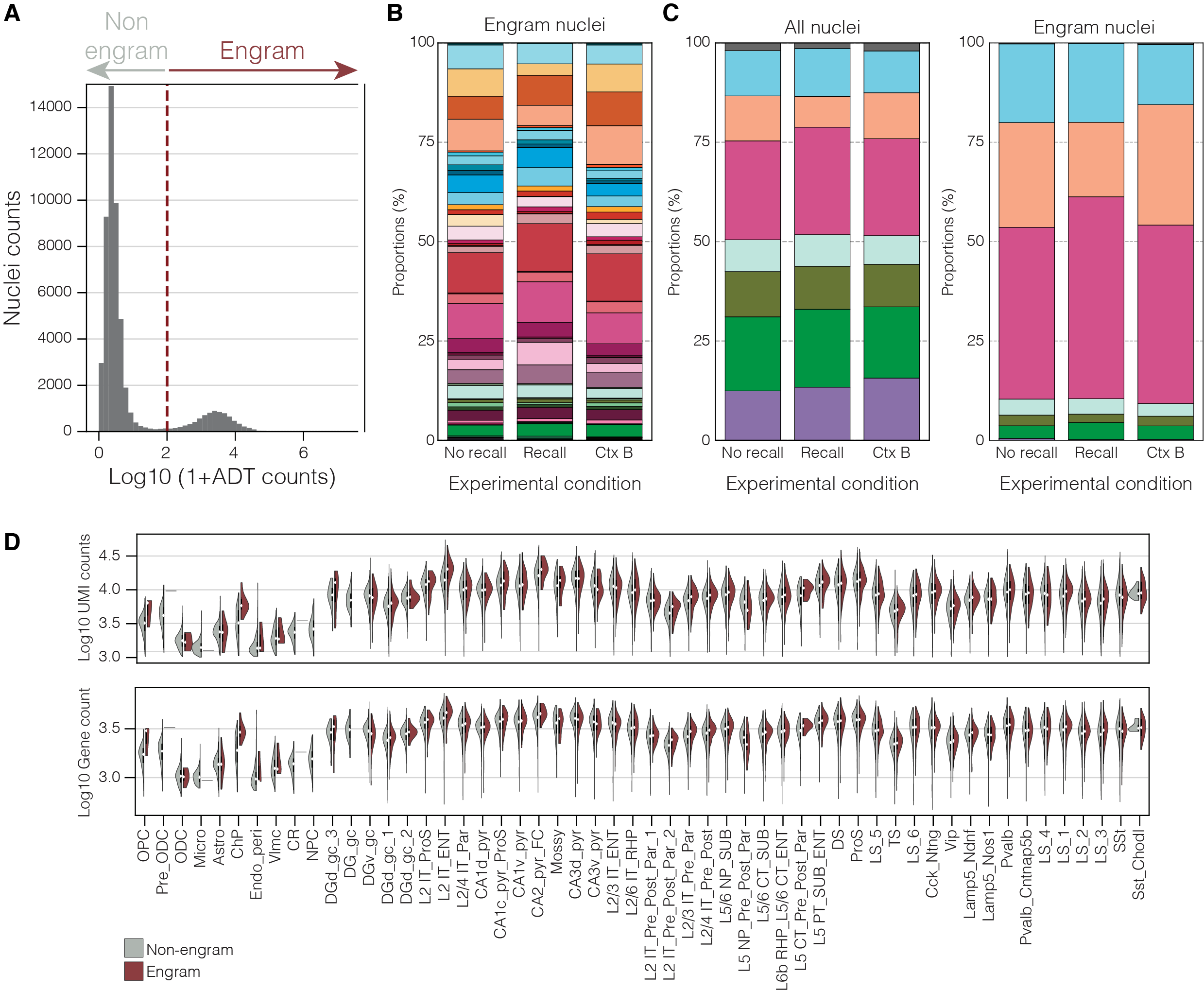

**fig. S5: CITE-seq detection of engram nuclei**

(**A**) Distribution of Antibody-Derived Tag (ADT) reads across all nuclei, enabling confident identification of engram and non-engram nuclei. Vertical dotted line indicates threshold for calling engram status. (**B**) Fraction of total engram nuclei assigned to each cluster, grouped by experimental condition. (**C**) Fraction of total nuclei (left panel) and total engram nuclei (right panel) assigned to each broad cell-type and grouped by experimental condition. (**D**) Number of UMIs (top) and genes (bottom) detected per nucleus across clusters, colored by engram status.

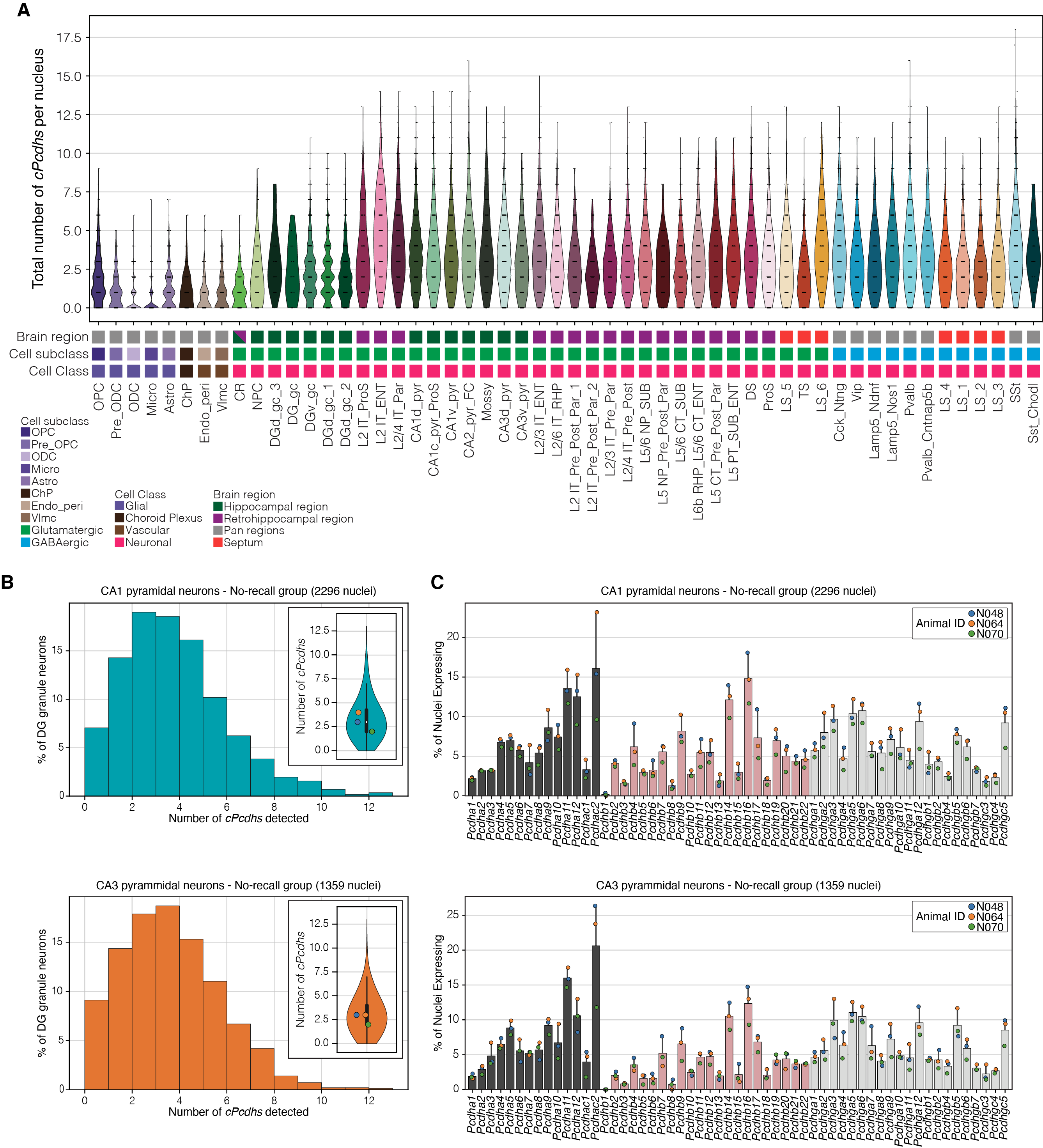

**fig. S6: Cell-type-specific expression patterns of *cPcdhs*.**

(**A**) snRNA-seq distribution of *cPcdh* isoforms across all Leiden clusters. The bottom panel indicates the brain region, cell class and cell subclass annotations for each cluster. (**B**) Distribution of the number of *cPcdhs* detected per CA1 (top) and CA3 (bottom) pyramidal neuron in the no-recall group. Inset, violin plot of *cPcdhs* counts per cell, with individual points representing per-animal medians. The black internal box spans the interquartile range (IQR), the white line indicates the median, and whiskers extend to 1.5x IQR. (**C**) Proportion of CA1 (top) and CA3 (bottom) pyramidal cells expressing each *cPcdh* isoform in the no-recall group, with dot points representing per-animal proportions colored by animal and whiskers representing 95% confidence interval.

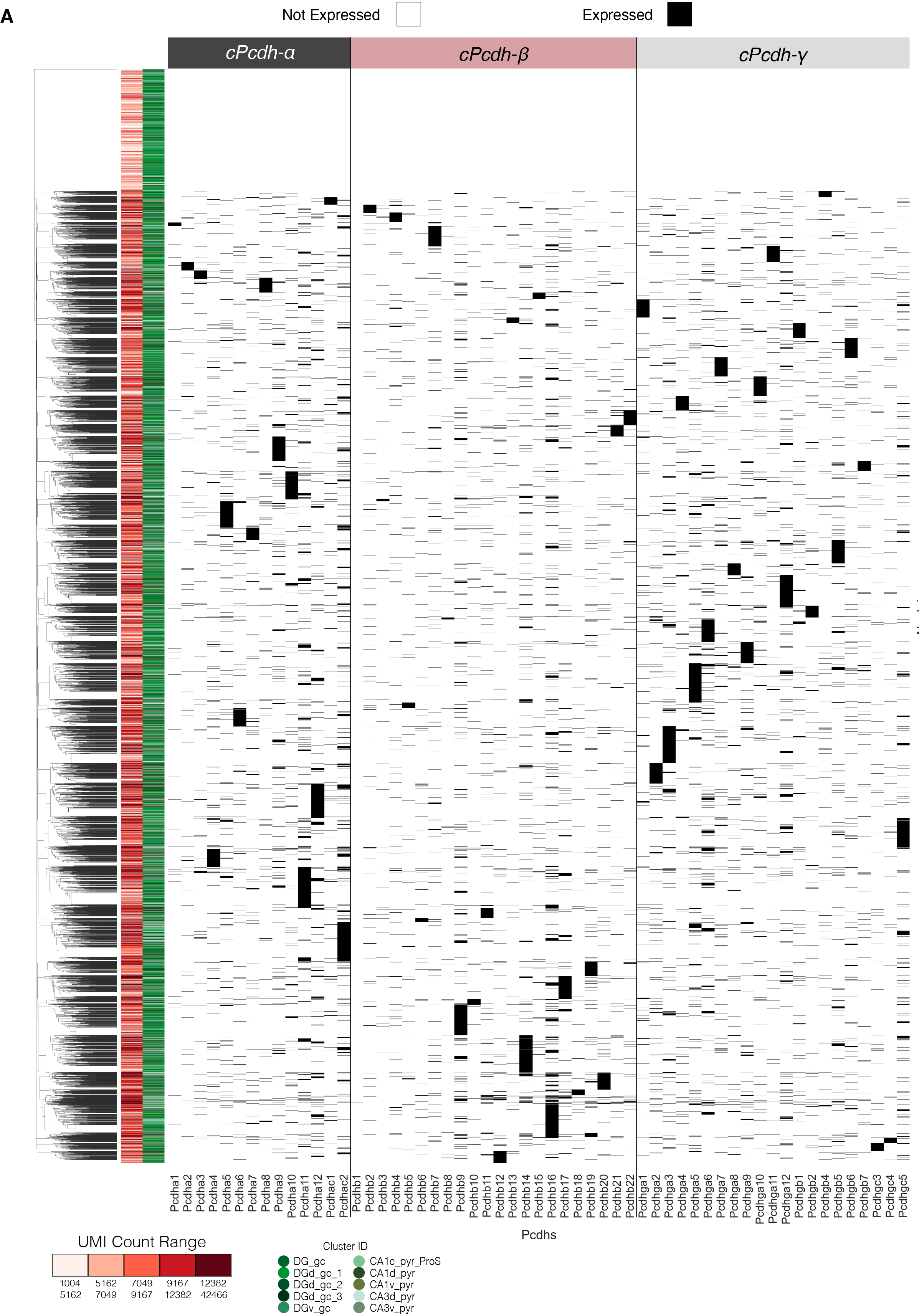

**fig. S7: Single-nucleus resolution map of *cPcdhs* expression across hippocampal DG, CA1 and CA3 principal neurons.**

Detection of individual *cPcdh* genes (x-axis) across single-nuclei corresponding to DG granule cells and CA1 and CA3 pyramidal neurons. Expression is displayed as binary detection (detected vs not detected), independent of transcript abundance. Nuclei (rows) were clustered using agglomerative hierarchical clustering with average linkage and Jaccard distance based on *cPcdh* expression patterns. Row colors indicate total UMI counts (left), binned into five equal-percentile groups, and cluster identity (right), providing context on sequencing depth and cell-type assignment, respectively.

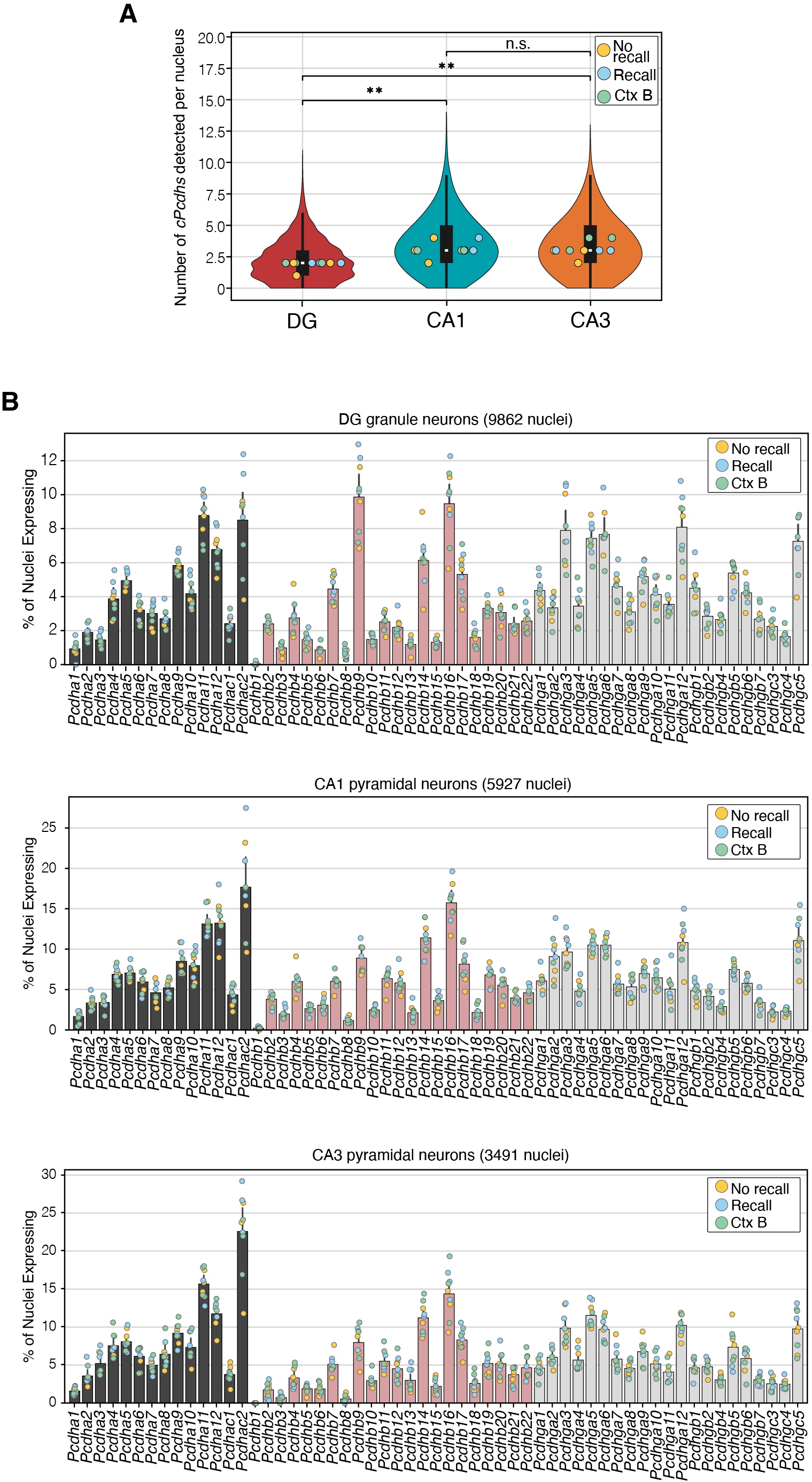

**fig. S8: Cell-type-specific expression patterns of *cPcdhs* are conserved across behavioral groups**

(**A**) Distribution of the number of *cPcdhs* detected per DG, CA1 and CA3 principal neuron across behavioral groups. The black internal box spans the interquartile range (IQR), the white line indicates the median, and whiskers extend to 1.5x IQR. Individual points represent per animal median colored by experimental group. Pairwise comparisons used Mann-Whitney U tests with Bonferroni-adjusted p-values on per-animal medians. ** p<0.01, n.s., not significant. (**B**) Proportion of DG (top), CA1 (middle) and CA3 (bottom) pyramidal cells across behavioral groups expressing each *cPcdh* isoform, with dot points representing per-animal proportions colored by experimental group and whiskers representing 95% confidence interval.

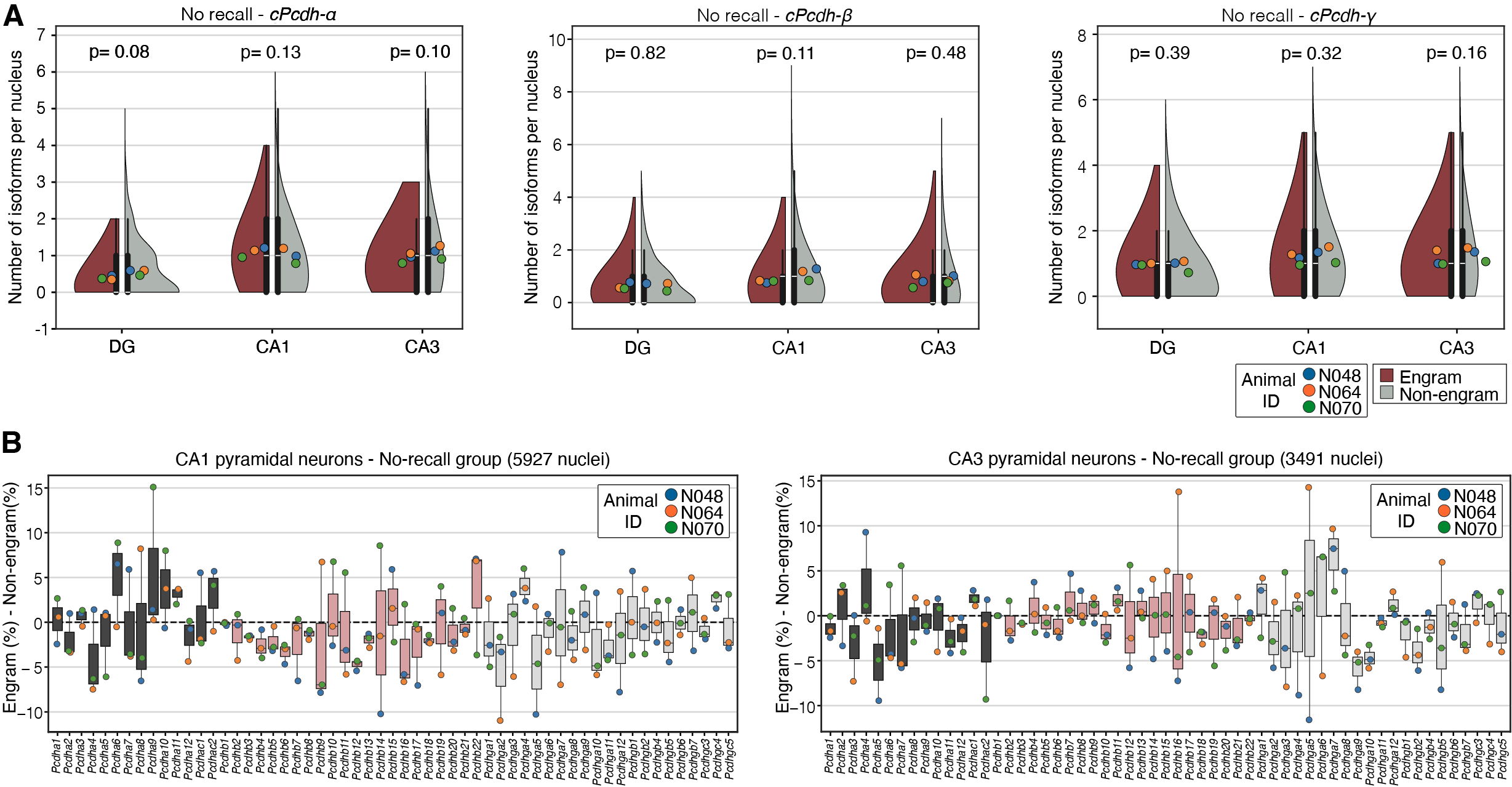

**fig. S9: *cPcdhs* expression pattern in engram and non-engram nuclei across hippocampal principal neurons.**

(**A**) snRNA-seq distribution of *cPcdh-α*, ***-****β* and ***-****γ*, in DG granule and CA1 and CA3 pyramidal cells from the no-recall group, colored by engram status. Individual points represent the mean values per animal and are colored by individual animals. The black boxes span the interquartile range (IQR), the white horizontal lines indicate the median, and whiskers extend to 1.5x IQR. Comparisons between engram and non-engram nuclei used Mann-Whitney U test on all nuclei. (**B**) Difference in the proportion of engram and non-engram CA1 (left) and CA3 (right) pyramidal cell nuclei expressing each *cPcdh* isoform in the no-recall condition. Individual points represent values from individual animals and are colored by animals. The boxes span the interquartile range (IQR) with black horizontal lines indicating the median, and whiskers extend to 1.5x IQR.

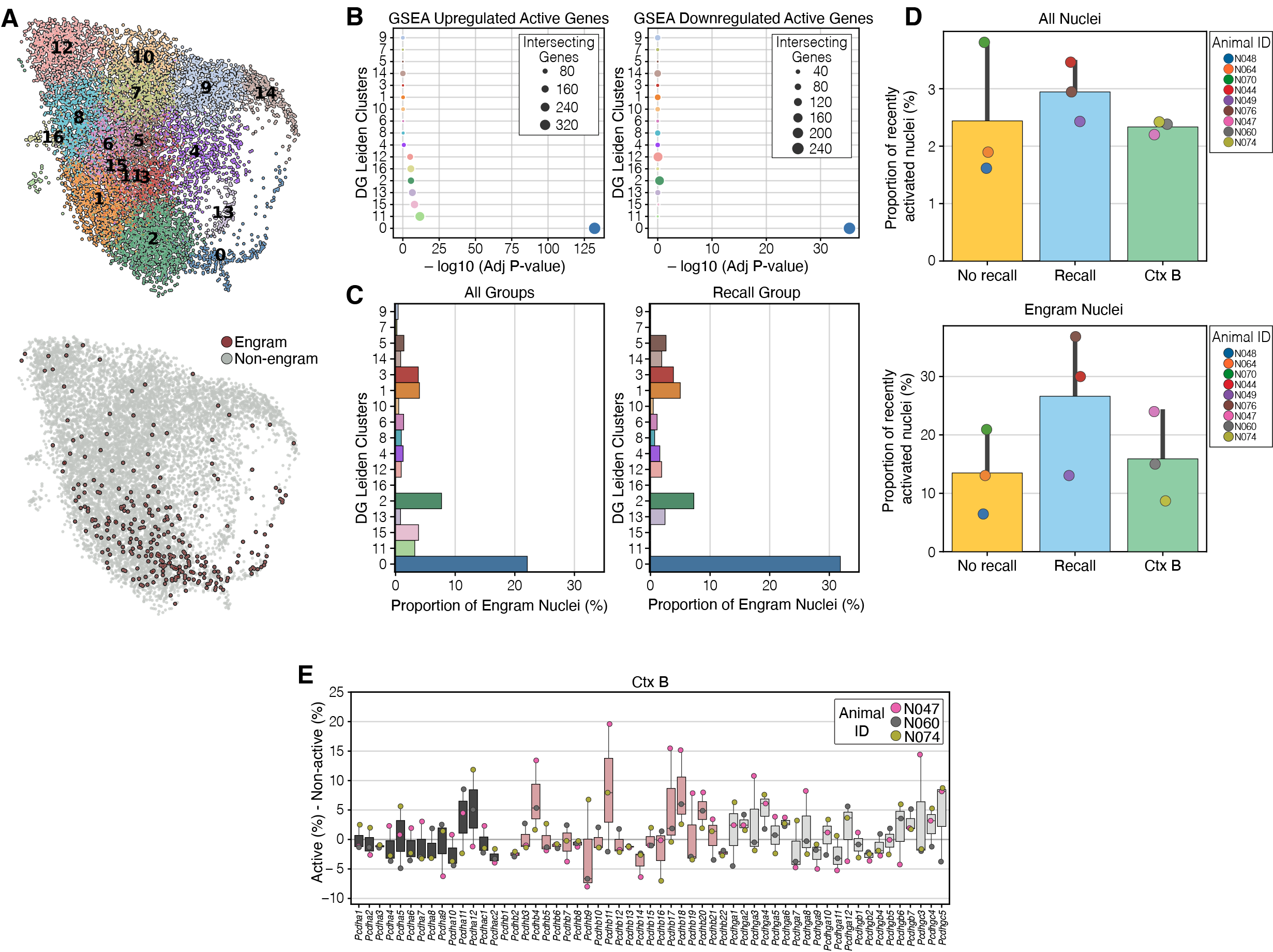

**fig. S10: Identification of recently activated nuclei.**

(**A**) UMAP of snRNA-seq data for the DG granule nuclei only, colored by fine Leiden clustering (top) and engram status (bottom). (**B**) Gene set enrichment analysis (GSEA) of genes previously reported to be upregulated (left) or downregulated (right) in recently active DG granule nuclei (from Lacar et al., 2016). across DG granule nuclei fine Leiden clusters. (**C**) Percentage of engram nuclei within each fine DG Leiden cluster across all experimental groups (left) or in the recall group only (right). (**D**) Bar plot showing the percentage of recently activated DG nuclei (top) and recently activated DG engram nuclei (bottom) in each experimental condition. Dots represent per-animal percentages and are colored by individual animals, and whiskers representing 95% confidence intervals. (**E**) Difference in *cPcdh* isoform expression proportions between active and non-active DG granule nuclei for the Ctx B group. The boxes span the interquartile range (IQR) with black horizontal lines indicating the median, and whiskers extend to 1.5x IQR.

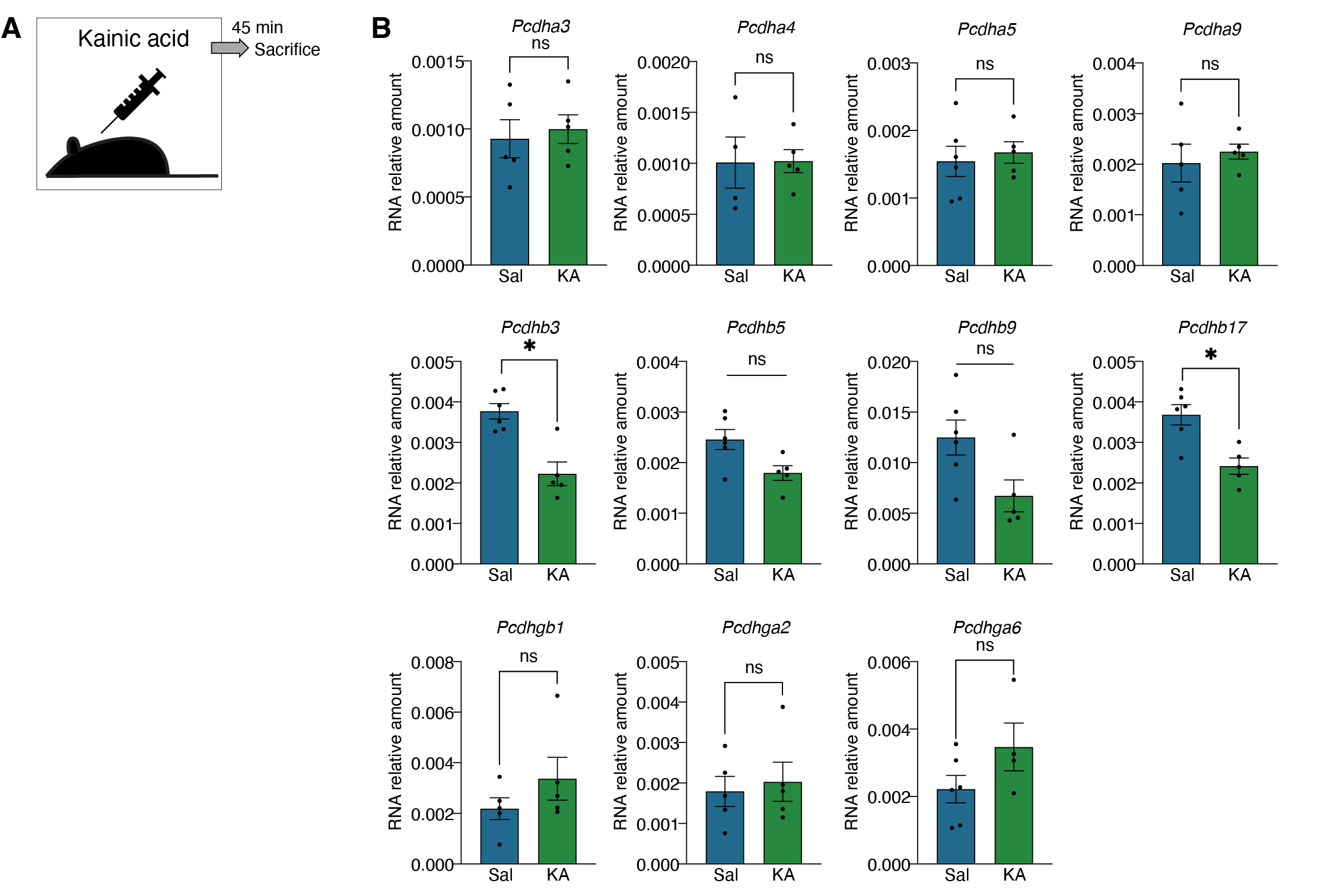

**fig. S11: Kainic acid induced neuronal activation does not refine *cPcdh* expression levels.**

(**A**). Experimental design. (**B**) Hippocampal expression levels of several *cPcdh* isoforms measured by qPCR. Data presented as mean ± SEM. n= 4-6. Student’s *t-*test, False discovery rate. * q value < 0.05; ns, not-significant.

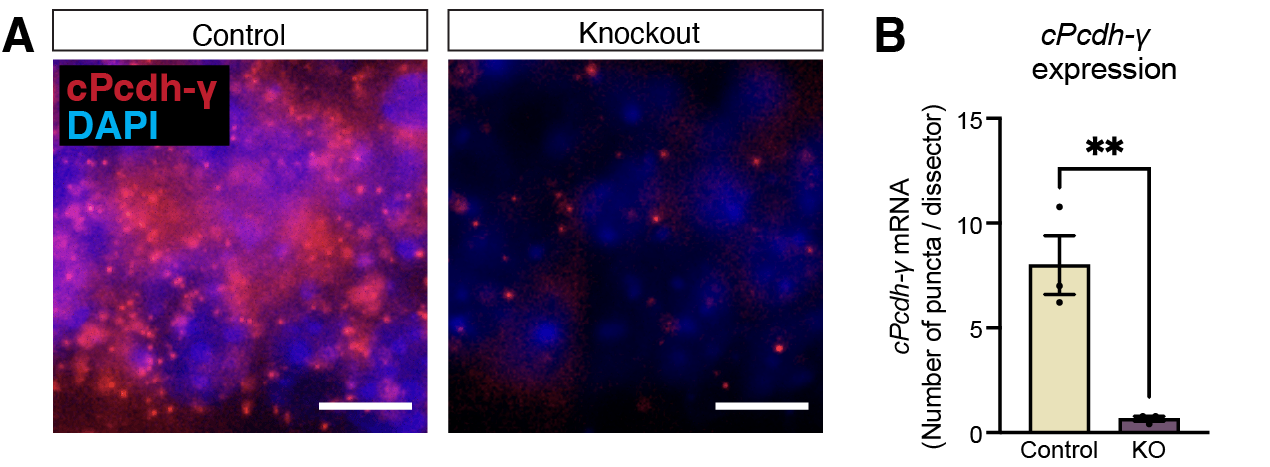

**fig. S12: Depletion of** *cPcdh-γ* **in the hippocampus.**

(**A**) Detection of *cPcdh-γ* isoforms mRNA in the DG by RNAscope. Scale bar, 10 µm. (**B**) Quantification of the number of *cPcdh-γ* mRNA puncta detected per 11 µm-side square dissector. Data presented as mean ± SEM. n = 3. Student’s *t-*test. ** p<0.01.

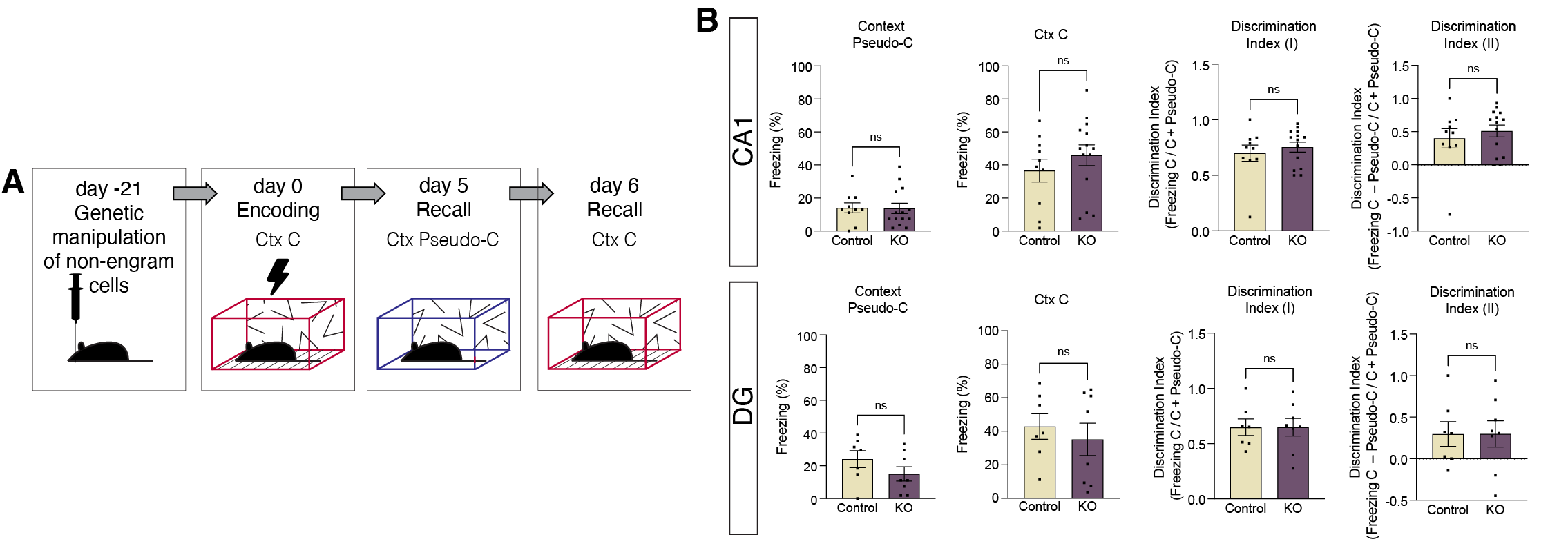

**fig. S13: Context discrimination is not affected by *cPcdh-γ* depletion.**

(**A**) Experimental timeline. (**B**). Freezing levels (left) and discrimination indexes (right) of control and KO mice. n = 10 - 14 (CA1, upper row); n = 7 - 8 DG, lower row). Student’s *t-*test.

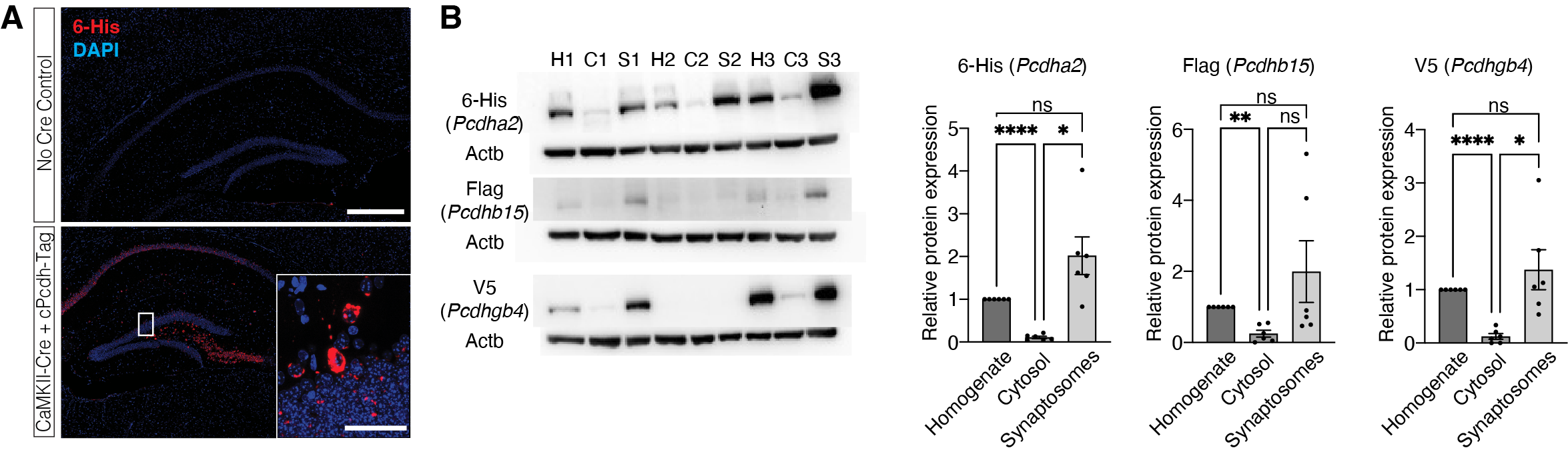

**fig. S14: Overexpressed tagged-*cPcdhs* localize to synaptosomes.**

(**A**) Representative image showing the detection of overexpressed 6-His-tagged Pcdha2 in the hippocampus only in the presence of the CaMKII-Cre driver. Scale bars: 500 µm; inset, 50 µm. (**B**) Western blot detection of tagged cPcdhs in homogenate (H), cytosol (C) and synaptosomes (S) fractions, demonstrating synaptosomal enrichment (left). Bar plots showing the quantification of expression levels relative to housekeeping actin protein (Actb) (right). Data presented as mean ± SEM. n = 6. Repeated measures ANOVA, Tukey’s multiple comparisons test. * p<0.05; ** p < 0.01; **** p < 0.0001; ns, not-significant.

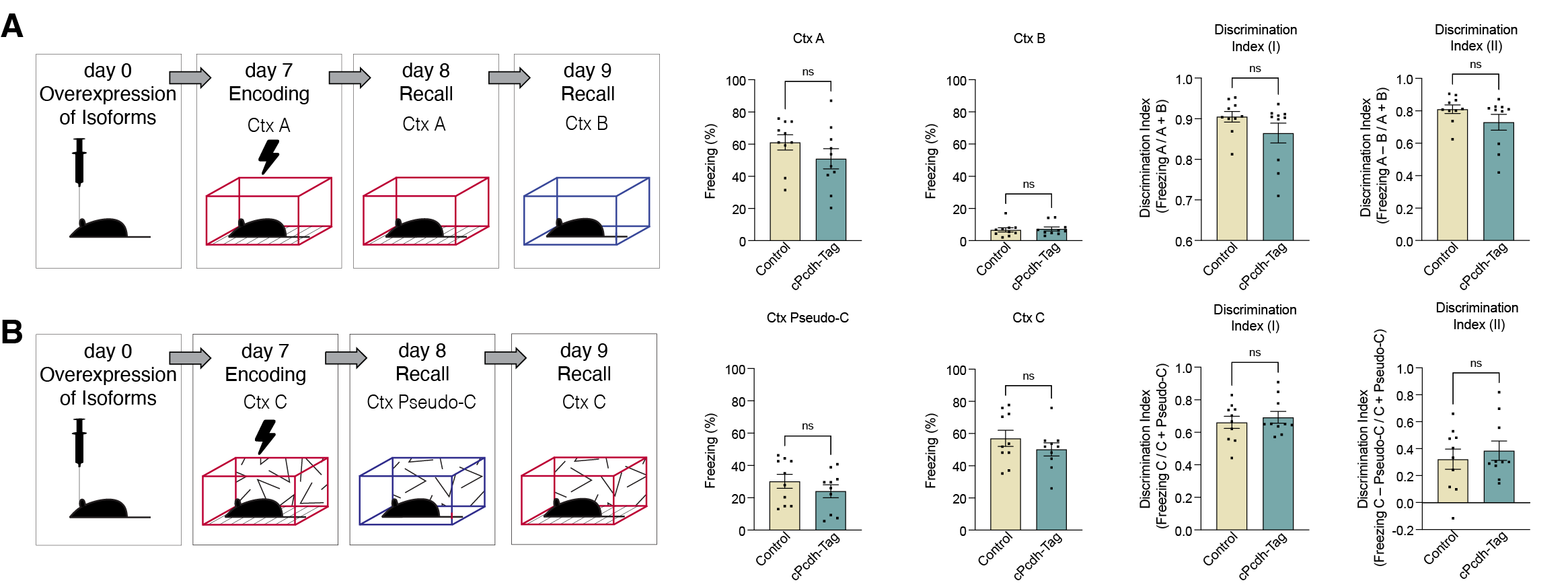

**fig. S15: Memory encoding and specificity are not affected by *cPcdh* overexpression.**

(**A**) Left, experimental timeline for distinct context discrimination. Right, freezing levels and discrimination indexes of control and cDNAs (*cPcdh* isoforms overexpression) groups. (**B**) Left, experimental timeline for similar context discrimination. Right, freezing levels and discrimination indexes of control and cDNAs (*cPcdh* isoforms overexpression) groups. Data presented as mean ± SEM. n = 10. Student’s *t-*test.

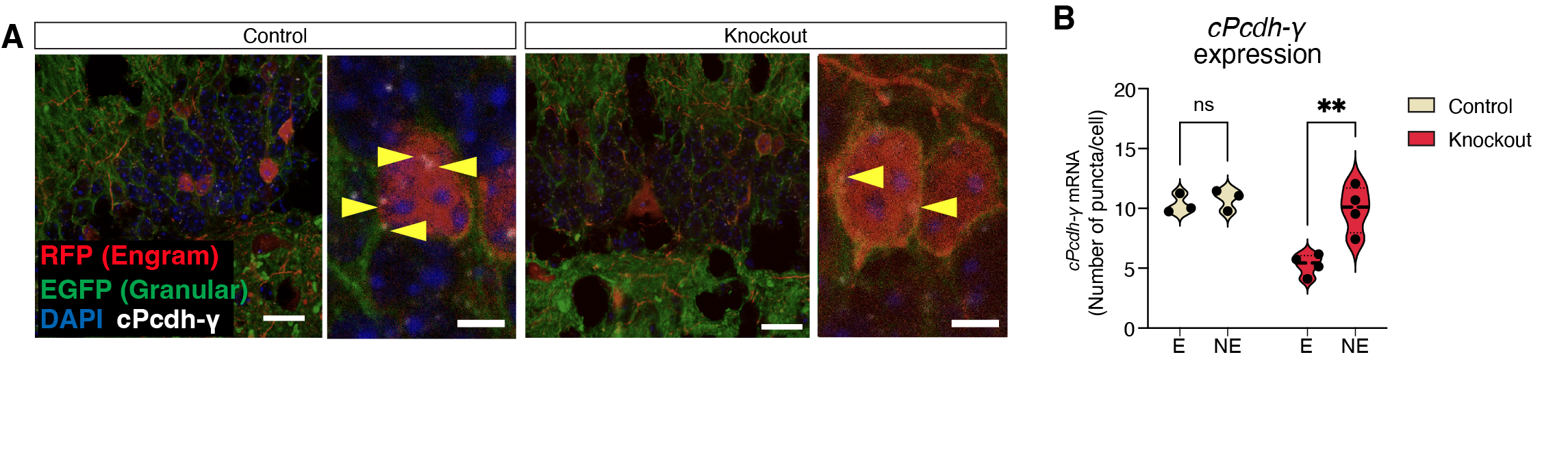

**fig. S16: Depletion of *cPcdh-γ* in engram cells.**

(**A**) Detection of *cPcdh-γ* isoforms mRNA in the DG by RNAscope (yellow arrowheads) in engram (RFP+) and granular (CamKII-EYFP+) cells. Scale bars: 20 µm; inset, 5 µm. (**B**). Quantification of the number of *cPcdh-γ* mRNA puncta detected per engram (E) and non-engram (NE) cell. n = 3 - 4 mice; 35 cells/animals from at least 3 DG sections. Repeated measures two-way ANOVA, Sidak’s multiple comparisons test. ** p<0.01; ns, not significant.

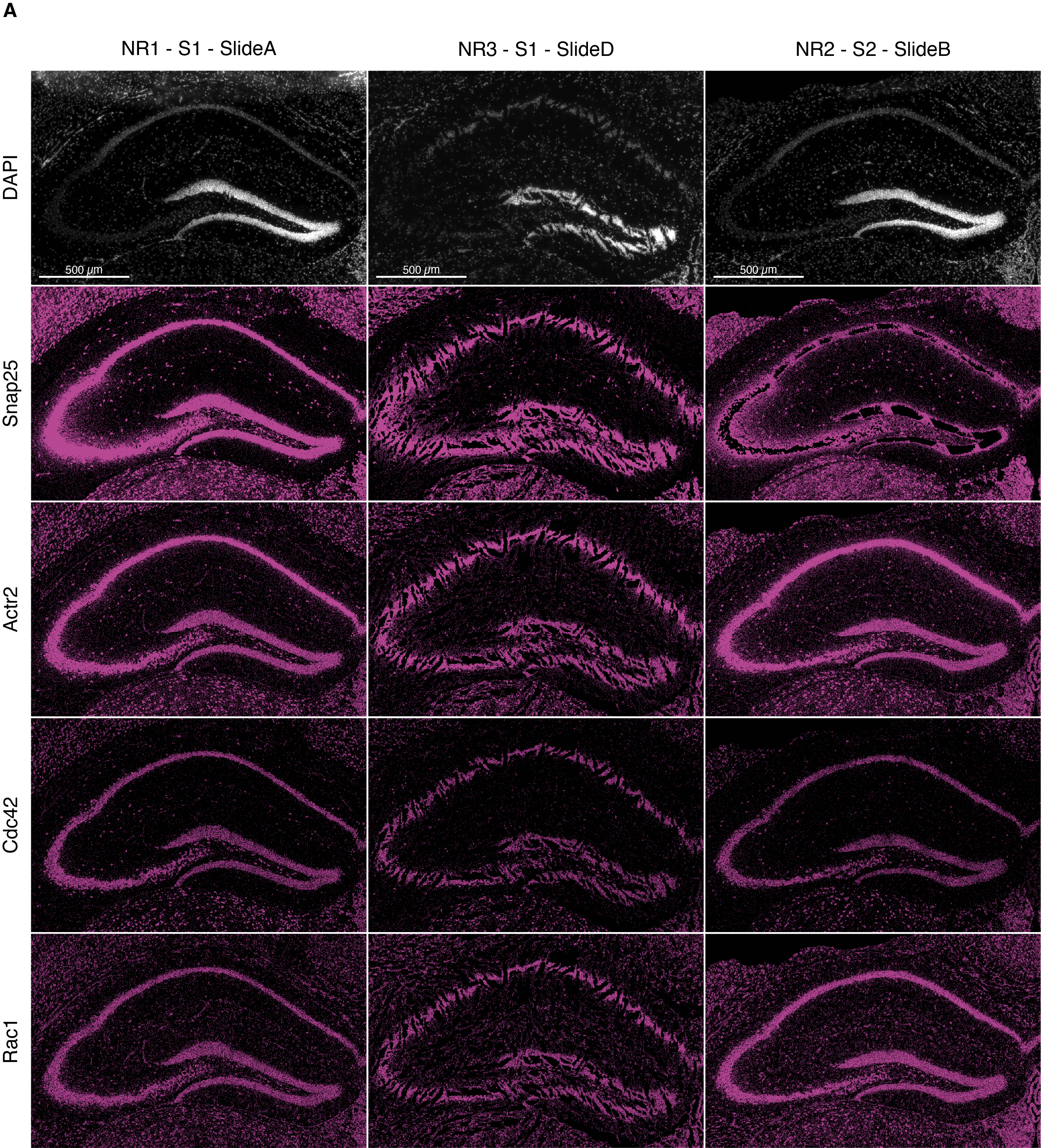

**fig. S17: Exclusion criteria for MERSCOPE-processed sections.**

Representative MERSCOPE images of DAPI staining (top row) and expression patterns of the four broadly expressed genes (*Snap25*, *Actr2*, *Cdc42*, and *Rac1*) used for the analysis of dentate gyrus (DG) spatial transcript aggregation score. All sections are from no-recall (NR) animals. The first column shows a high quality section included in all analyses. The second column shows a section with evident processing-related artifacts; such sections were excluded from all analyses. The third column shows a section with an imaging artifact affecting Snap25 (likely due to optical saturation during MERSCOPE acquisition); such sections were excluded from the dentate gyrus (DG) spatial transcript aggregation score analysis. Also see table S3.

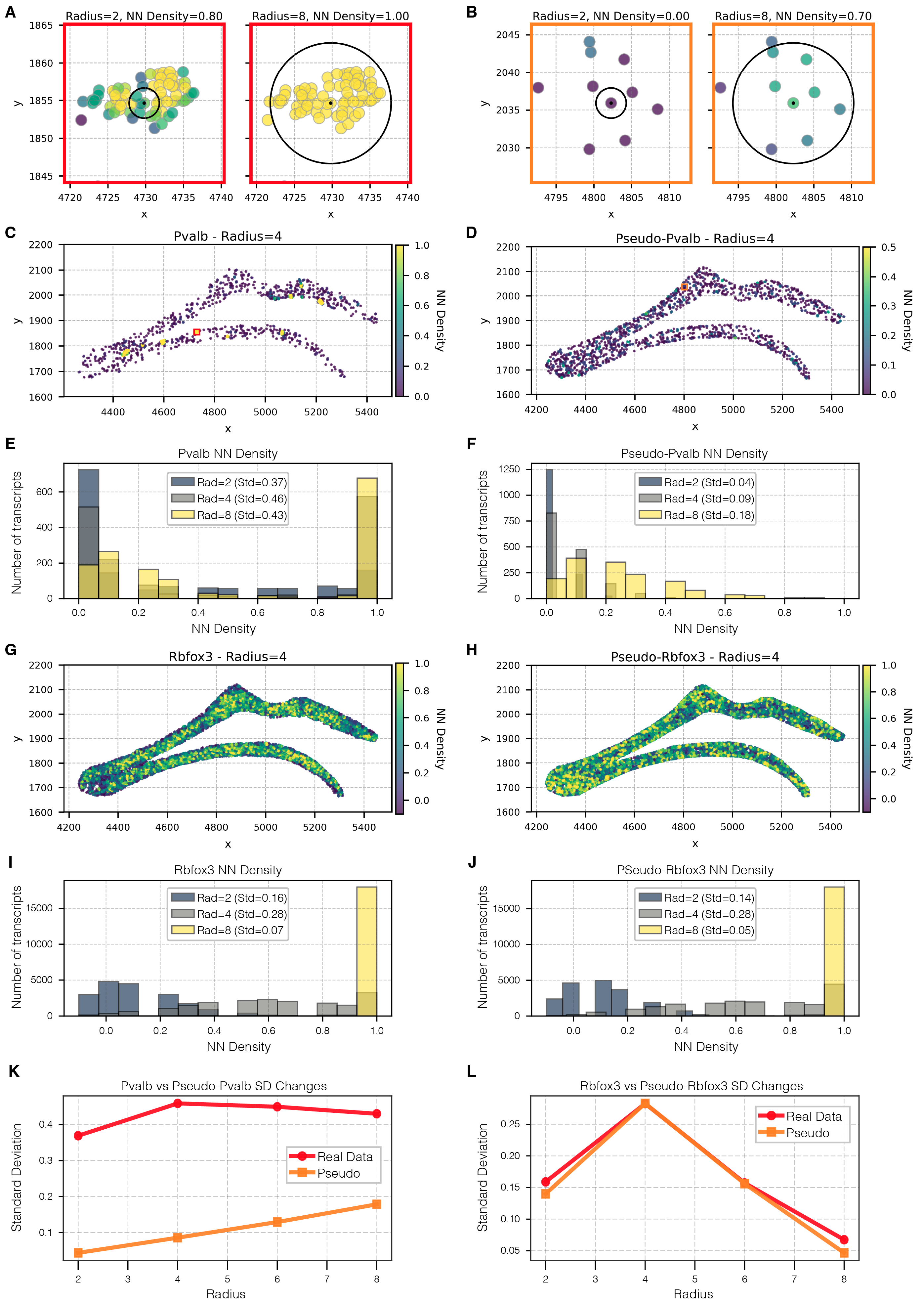

**fig. S18: Quantification of transcript spatial aggregation in the dentate gyrus (DG)**

(**A** and **B**) MERSCOPE spatial transcript plots, showing x-y coordinates, for Pvalb and Pseudo-Pvalb respectively. Black circles indicate the radii (2 µm and 8 µm) at which k-nearest neighbor (NN) density was calculated for the data point marked with a black dot. (A and B) are expanded views of the regions indicated by red and orange squares in (**C** and **D**), respectively. Data point color indicates the proportion of NNs within a given radius. (**E** and **F**) Distribution of transcript NN density at radii of 2, 4, and 8 µm for Pvalb and Pseudo-Pvalb respectively. (**G** and **H**) MERSCOPE spatial transcript plots, showing x-y coordinates, for Rbfox3 and Pseudo-Rbfox3 respectively; data point color indicates NN density. (**I** and **J**) Distribution of transcript NN density at radii of 2, 4, and 8 µm for Rbfox3 and Pseudo-Rbfox3 respectively. (**K** and **L**) Radii against standard deviation (SD) for actual gene (red) and pseudo-gene (orange) for Pvalb and Rbfox3, respectively. The spatial aggregation score is calculated as the sum of the SD differences between the red and orange values (dots).

**Supplementary Tables:**

**Table S1:** Custom gene panel for the MERFISH experiments.

| **Gene name** | **ENSMUSG ID** |
| --- | --- |
| **Pcdha1** | **ENSMUSG00000103442** |
| **Pcdha2** | **ENSMUSG00000104148** |
| **Pcdha3** | **ENSMUSG00000102312** |
| **Pcdha4** | **ENSMUSG00000104252** |
| **Pcdha5** | **ENSMUSG00000103092** |
| **Pcdha6** | **ENSMUSG00000103707** |
| **Pcdha7** | **ENSMUSG00000104318** |
| **Pcdha8** | **ENSMUSG00000103800** |
| **Pcdha9** | **ENSMUSG00000103770** |
| **Pcdha10** | **ENSMUSG00000007440** |
| **Pcdha11** | **ENSMUSG00000102206** |
| **Pcdha12** | **ENSMUSG00000103310** |
| **Pcdhac1** | **ENSMUSG00000103255** |
| **Pcdhac2** | **ENSMUSG00000102697** |
| **Pcdhb1** | **ENSMUSG00000051663** |
| **Pcdhb2** | **ENSMUSG00000051599** |
| **Pcdhb3** | **ENSMUSG00000045498** |
| **Pcdhb4** | **ENSMUSG00000045689** |
| **Pcdhb5** | **ENSMUSG00000063687** |
| **Pcdhb6** | **ENSMUSG00000051678** |
| **Pcdhb7** | **ENSMUSG00000045062** |
| **Pcdhb8** | **ENSMUSG00000045876** |
| **Pcdhb9** | **ENSMUSG00000051242** |
| **Pcdhb10** | **ENSMUSG00000045657** |
| **Pcdhb11** | **ENSMUSG00000051486** |
| **Pcdhb12** | **ENSMUSG00000043458** |
| **Pcdhb13** | **ENSMUSG00000047307** |
| **Pcdhb14** | **ENSMUSG00000044043** |
| **Pcdhb15** | **ENSMUSG00000047033** |
| **Pcdhb16** | **ENSMUSG00000047910** |
| **Pcdhb17** | **ENSMUSG00000046387** |
| **Pcdhb18** | **ENSMUSG00000048347** |
| **Pcdhb19** | **ENSMUSG00000043313** |
| **Pcdhb20** | **ENSMUSG00000046191** |
| **Pcdhb21** | **ENSMUSG00000044022** |
| **Pcdhb22** | **ENSMUSG00000073591** |
| **Pcdhga1** | **ENSMUSG00000103144** |
| **Pcdhga2** | **ENSMUSG00000103332** |
| **Pcdhga3** | **ENSMUSG00000104346** |
| **Pcdhgb1** | **ENSMUSG00000103037** |
| **Pcdhga4** | **ENSMUSG00000103677** |
| **Pcdhgb2** | **ENSMUSG00000102748** |
| **Pcdhga5** | **ENSMUSG00000103567** |
| **Pcdhga6** | **ENSMUSG00000103793** |
| **Pcdhga7** | **ENSMUSG00000103472** |
| **Pcdhgb4** | **ENSMUSG00000103585** |
| **Pcdhga8** | **ENSMUSG00000103897** |
| **Pcdhgb5** | **ENSMUSG00000103749** |
| **Pcdhga9** | **ENSMUSG00000102440** |
| **Pcdhgb6** | **ENSMUSG00000103088** |
| **Pcdhga10** | **ENSMUSG00000102222** |
| **Pcdhgb7** | **ENSMUSG00000104063** |
| **Pcdhga11** | **ENSMUSG00000102742** |
| **Pcdhgb8** | **ENSMUSG00000103081** |
| **Pcdhga12** | **ENSMUSG00000102428** |
| **Pcdhgc3** | **ENSMUSG00000102918** |
| **Pcdhgc4** | **ENSMUSG00000023036** |
| **Pcdhgc5** | **ENSMUSG00000102543** |
| **Pcdh1** | **ENSMUSG00000051375** |
| **Pcdh7** | **ENSMUSG00000029108** |
| **Pcdh9** | **ENSMUSG00000055421** |
| **Pcdh11x** | **ENSMUSG00000034755** |
| **Pcdh20** | **ENSMUSG00000050505** |
| **Pcdh8** | **ENSMUSG00000036422** |
| **Pcdh10** | **ENSMUSG00000049100** |
| **Pcdh12** | **ENSMUSG00000024440** |
| **Pcdh17** | **ENSMUSG00000035566** |
| **Pcdh18** | **ENSMUSG00000037892** |
| **Pcdh19** | **ENSMUSG00000051323** |
| **Pcdh15** | **ENSMUSG00000052613** |
| **Dchs1** | **ENSMUSG00000036862** |
| **Cdhr1** | **ENSMUSG00000021803** |
| **Cdhr5** | **ENSMUSG00000025497** |
| **Dscam** | **ENSMUSG00000050272** |
| **Cdh2** | **ENSMUSG00000024304** |
| **Ncam1** | **ENSMUSG00000039542** |
| **Efnb3** | **ENSMUSG00000003934** |
| **Ephb3** | **ENSMUSG00000005958** |
| **Nlgn2** | **ENSMUSG00000051790** |
| **Nlgn1** | **ENSMUSG00000063887** |
| **Nlgn3** | **ENSMUSG00000031302** |
| **Nrxn1** | **ENSMUSG00000024109** |
| **Nrxn2** | **ENSMUSG00000033768** |
| **Nrxn3** | **ENSMUSG00000066392** |
| **Ablim3** | **ENSMUSG00000032735** |
| **Cadm1** | **ENSMUSG00000032076** |
| **Cadm2** | **ENSMUSG00000064115** |
| **Cadm3** | **ENSMUSG00000005338** |
| **Cadm4** | **ENSMUSG00000054793** |
| **Tenm3** | **ENSMUSG00000031561** |
| **Cbln2** | **ENSMUSG00000024647** |
| **Fyn** | **ENSMUSG00000019843** |
| **Ptk2** | **ENSMUSG00000022607** |
| **Dnmt3b** | **ENSMUSG00000027478** |
| **Smad3** | **ENSMUSG00000032402** |
| **Ptk2b** | **ENSMUSG00000059456** |
| **Prkca** | **ENSMUSG00000050965** |
| **Homer1** | **ENSMUSG00000007617** |
| **Creb1** | **ENSMUSG00000025958** |
| **Egr1** | **ENSMUSG00000038418** |
| **Crebbp** | **ENSMUSG00000022521** |
| **Fos** | **ENSMUSG00000021250** |
| **Arc** | **ENSMUSG00000022602** |
| **Junb** | **ENSMUSG00000052837** |
| **Atf3** | **ENSMUSG00000026628** |
| **Cdc42** | **ENSMUSG00000006699** |
| **Rac1** | **ENSMUSG00000001847** |
| **Actr2** | **ENSMUSG00000020152** |
| **Il17a** | **ENSMUSG00000025929** |
| **H2-K1** | **ENSMUSG00000061232** |
| **Adam10** | **ENSMUSG00000054693** |
| **Ppm1f** | **ENSMUSG00000026181** |
| **Lnpep** | **ENSMUSG00000023845** |
| **Cldn5** | **ENSMUSG00000041378** |
| **Adgrl4** | **ENSMUSG00000039167** |
| **Mag** | **ENSMUSG00000036634** |
| **Mog** | **ENSMUSG00000076439** |
| **Pdgfra** | **ENSMUSG00000029231** |
| **Olig2** | **ENSMUSG00000039830** |
| **C1ql1** | **ENSMUSG00000045532** |
| **Aqp4** | **ENSMUSG00000024411** |
| **Gfap** | **ENSMUSG00000020932** |
| **C1qa** | **ENSMUSG00000036887** |
| **Tyrobp** | **ENSMUSG00000030579** |
| **Rbfox3** | **ENSMUSG00000025576** |
| **Snap25** | **ENSMUSG00000027273** |
| **Gad1** | **ENSMUSG00000070880** |
| **Gad2** | **ENSMUSG00000026787** |
| **Sst** | **ENSMUSG00000004366** |
| **Pvalb** | **ENSMUSG00000005716** |
| **Vip** | **ENSMUSG00000019772** |
| **Lamp5** | **ENSMUSG00000027270** |
| **Ankfn1** | **ENSMUSG00000047773** |
| **Ano1** | **ENSMUSG00000031075** |
| **Scn5a** | **ENSMUSG00000032511** |
| **Pld5** | **ENSMUSG00000055214** |
| **Eomes** | **ENSMUSG00000032446** |
| **Corin** | **ENSMUSG00000005220** |
| **Postn** | **ENSMUSG00000027750** |

**Table S2:** QC metrics for the snRNA-seq and *cPcdhs* pulldown libraries

Table S2 Sheet1: QC metrics for the single nucleus RNA-seq libraries

| RL number | RL4517 | RL4545 | RL4547 | RL4979 | RL4981 | RL4983 | RL4985 | RL4987 | RL4989 |
| --- | --- | --- | --- | --- | --- | --- | --- | --- | --- |
| Animal ID | N044 | N047 | N048 | N049 | N060 | N064 | N070 | N074 | N076 |
| Estimated Number of Cells | 6 142 | 6 101 | 6 641 | 5 453 | 6 787 | 7 418 | 9 232 | 7 468 | 7 091 |
| Mean Reads per Cell | 24 422 | 24 586 | 22 587 | 30 126 | 22 396 | 21 110 | 15 721 | 20 179 | 20 014 |
| Median Genes per Cell | 2 934 | 2 877 | 2 897 | 3 268 | 2 729 | 2 790 | 2 210 | 2 586 | 2 763 |
| Number of Reads | 150 000 000 | 150 000 000 | 150 000 000 | 164 274 747 | 152 002 735 | 156 596 212 | 145 132 984 | 150 697 773 | 141 920 212 |
| Valid Barcodes | 87,40% | 86,80% | 86,80% | 86,20% | 86,90% | 87,30% | 87,70% | 88,20% | 86,70% |
| Sequencing Saturation | 41,90% | 40,50% | 36,70% | 43,60% | 40,40% | 37,10% | 31,20% | 33,50% | 32,50% |
| Q30 Bases in Barcode | 95,20% | 95,50% | 95,50% | 96,60% | 96,50% | 96,70% | 96,40% | 96,60% | 96,40% |
| Q30 Bases in RNA Read | 88,40% | 89,50% | 90,70% | 92,50% | 92,50% | 92,90% | 92,00% | 92,60% | 92,60% |
| Q30 Bases in UMI | 95,00% | 95,30% | 95,30% | 96,40% | 96,40% | 96,60% | 96,30% | 96,40% | 96,30% |
| Reads Mapped to Genome | 91,60% | 91,30% | 91,60% | 93,00% | 93,00% | 93,10% | 90,80% | 91,90% | 92,50% |
| Reads Mapped Confidently to Genome | 89,90% | 89,50% | 89,80% | 91,40% | 91,30% | 91,40% | 89,10% | 90,10% | 90,80% |
| Reads Mapped Confidently to Intergenic Regions | 4,90% | 5,50% | 5,30% | 5,10% | 5,30% | 5,40% | 5,40% | 5,50% | 5,20% |
| Reads Mapped Confidently to Intronic Regions | 55,10% | 55,00% | 56,60% | 57,90% | 57,50% | 58,00% | 59,90% | 61,50% | 58,20% |
| Reads Mapped Confidently to Exonic Regions | 29,90% | 29,10% | 28,00% | 28,40% | 28,40% | 27,90% | 23,80% | 23,20% | 27,40% |
| Reads Mapped Confidently to Transcriptome | 78,20% | 77,70% | 77,80% | 79,40% | 79,80% | 79,50% | 77,90% | 78,80% | 79,20% |
| Reads Mapped Antisense to Gene | 6,30% | 5,80% | 6,30% | 6,40% | 5,60% | 5,90% | 5,30% | 5,40% | 5,90% |
| Fraction Reads in Cells | 80,90% | 81,30% | 81,80% | 84,70% | 81,70% | 81,40% | 76,80% | 74,20% | 81,00% |
| Total Genes Detected | 25 002 | 25 184 | 25 361 | 25 074 | 25 248 | 25 414 | 25 153 | 24 934 | 25 021 |
| Median UMI Counts per Cell | 7 426 | 7 351 | 7 439 | 9 207 | 6 879 | 7 040 | 5 110 | 6 522 | 6 955 |
| Antibody: Number of Reads | 12 291 714 | 27 086 679 | 22 849 538 | 13 940 245 | 18 065 276 | 17 613 267 | 22 753 301 | 16 859 327 | 13 708 516 |
| Antibody: Mean Reads per Cell | 2 001 | 4 440 | 3 441 | 2 556 | 2 662 | 2 374 | 2 465 | 2 258 | 1 933 |
| Antibody: Valid Barcodes | 96,00% | 95,50% | 95,60% | 94,90% | 96,00% | 94,20% | 95,90% | 90,80% | 95,10% |
| Antibody: Sequencing Saturation | 79,80% | 89,80% | 89,00% | 84,70% | 89,10% | 87,20% | 85,10% | 85,70% | 84,20% |
| Antibody: Q30 Bases in Barcode | 96,10% | 94,20% | 94,40% | 96,20% | 96,50% | 96,40% | 96,40% | 96,30% | 96,30% |
| Antibody: Q30 Bases in Antibody Read | 94,10% | 92,40% | 93,10% | 96,50% | 96,00% | 96,00% | 96,30% | 96,20% | 96,50% |
| Antibody: Q30 Bases in UMI | 95,50% | 93,80% | 94,10% | 96,00% | 96,30% | 96,50% | 96,20% | 96,10% | 96,20% |
| Antibody: Fraction Antibody Reads | 92,70% | 89,60% | 89,90% | 87,90% | 91,90% | 88,00% | 91,80% | 82,70% | 89,10% |
| Antibody: Fraction Antibody Reads Usable | 18,40% | 40,00% | 40,60% | 44,80% | 19,70% | 39,80% | 35,70% | 48,80% | 37,60% |
| Antibody: Antibody Reads Usable per Cell | 369 | 1 778 | 1 398 | 1 145 | 524 | 945 | 879 | 1 101 | 726 |
| Antibody: Fraction Antibody Reads in Aggregate Barcodes | 41,70% | 9,10% | 13,00% | 0,00% | 49,10% | 17,40% | 27,40% | 0,00% | 14,10% |
| Antibody: Fraction Unrecognized Antibody | 7,30% | 10,40% | 10,10% | 12,10% | 8,10% | 12,00% | 8,20% | 17,30% | 10,90% |
| Antibody: Antibody Reads in Cells | 20,40% | 45,70% | 46,30% | 52,10% | 21,90% | 46,30% | 39,70% | 60,30% | 43,10% |
| Antibody: Median UMIs per Cell (summed over all recognized antibody barcodes) | 13 | 19 | 16 | 15 | 12 | 14 | 16 | 14 | 14 |

Table S2 Sheet2: QC metrics for the Pcdhs pulldown libraries

| RL number | RL5026_1_N044 | RL5026_2_N047 | RL5026_3_N048 | RL5027_1_N049 | RL5027_2_N060 | RL5027_3_N064 | RL5028_1_N070 | RL5028_2_N074 | RL5028_3_N076 |
| --- | --- | --- | --- | --- | --- | --- | --- | --- | --- |
| Animal ID | N044 | N047 | N048 | N049 | N060 | N064 | N070 | N074 | N076 |
| Estimated Number of Cells | 3 877 | 3 930 | 4 571 | 3 752 | 4 330 | 4 951 | 5 706 | 4 588 | 5 005 |
| Mean Reads per Cell | 2 389 | 2 482 | 1 989 | 2 203 | 1 967 | 1 903 | 1 335 | 1 455 | 1 572 |
| Number of Reads | 9 263 297 | 9 752 639 | 9 092 742 | 8 264 574 | 8 516 781 | 9 422 865 | 7 616 143 | 6 675 250 | 7 869 798 |
| Valid Barcodes | 95,60% | 95,40% | 94,90% | 95,10% | 94,90% | 94,90% | 94,90% | 94,20% | 94,80% |
| Targeted Sequencing Saturation | 99,80% | 99,80% | 99,70% | 99,80% | 99,70% | 99,70% | 99,70% | 99,70% | 99,60% |
| Q30 Bases in Barcode | 96,00% | 95,90% | 96,00% | 95,80% | 96,00% | 96,10% | 95,90% | 95,80% | 95,90% |
| Q30 Bases in RNA Read | 91,30% | 90,60% | 91,60% | 91,40% | 90,90% | 91,70% | 90,40% | 91,20% | 91,10% |
| Q30 Bases in UMI | 95,30% | 95,10% | 95,20% | 95,00% | 95,30% | 95,50% | 95,20% | 95,10% | 95,20% |
| Reads Mapped to Genome | 95,30% | 95,00% | 95,20% | 94,80% | 93,90% | 94,10% | 90,90% | 92,30% | 93,50% |
| Reads Mapped Confidently to Genome | 91,90% | 91,60% | 91,80% | 91,40% | 91,20% | 91,10% | 87,50% | 88,70% | 90,20% |
| Reads Mapped Confidently to Intergenic Regions | 0,40% | 0,30% | 0,40% | 0,30% | 0,50% | 0,40% | 0,30% | 0,50% | 0,40% |
| Reads Mapped Confidently to Intronic Regions | 3,20% | 2,70% | 3,70% | 2,90% | 5,10% | 4,50% | 3,30% | 4,50% | 3,40% |
| Reads Mapped Confidently to Exonic Regions | 88,30% | 88,50% | 87,70% | 88,30% | 85,60% | 86,20% | 83,90% | 83,70% | 86,50% |
| Reads Mapped Confidently to Transcriptome | 85,90% | 85,40% | 84,50% | 84,60% | 83,70% | 83,90% | 80,30% | 80,20% | 82,90% |
| Reads Mapped Confidently to the Targeted Transcriptome | 80,60% | 81,30% | 79,20% | 80,00% | 76,30% | 77,60% | 75,80% | 74,20% | 77,70% |
| Reads Mapped Confidently to the Non-Targeted Transcriptome | 5,30% | 4,10% | 5,30% | 4,60% | 7,30% | 6,30% | 4,50% | 6,00% | 5,20% |
| Reads Mapped Antisense to Gene | 4,10% | 4,30% | 5,20% | 4,70% | 4,90% | 4,60% | 4,50% | 5,70% | 5,00% |
| Fraction Reads in Cells | 66,60% | 63,20% | 64,10% | 78,30% | 72,60% | 73,90% | 71,00% | 70,10% | 72,50% |
| Mean Targeted Reads per Cell | 1 925 | 2 017 | 1 575 | 1 763 | 1 502 | 1 477 | 1 012 | 1 080 | 1 222 |
| Median Targeted Genes per Cell | 2 | 2 | 2 | 3 | 2 | 2 | 2 | 2 | 2 |
| Total Targeted Genes Detected | 57 | 57 | 57 | 57 | 57 | 57 | 57 | 57 | 57 |
| Median Targeted UMI Counts per Cell | 3 | 2 | 2 | 3 | 2 | 3 | 2 | 2 | 3 |
| Number of Targeted Genes | 57 | 57 | 57 | 57 | 57 | 57 | 57 | 57 | 57 |
| Number of Non-Targeted Genes | 33 556 | 33 556 | 33 556 | 33 556 | 33 556 | 33 556 | 33 556 | 33 556 | 33 556 |
| Number of Targeted Genes >= 10 UMIs | 56 | 56 | 56 | 56 | 56 | 56 | 56 | 56 | 56 |
| Number of Non-Targeted Genes >= 10 UMIs | 2 951 | 2 301 | 2 953 | 2 043 | 4 069 | 3 725 | 1 464 | 2 068 | 2 285 |
| Number of Enriched Targeted Genes | 56 | 56 | 56 | 56 | 56 | 56 | 56 | 56 | 56 |
| Number of Enriched Non-Targeted Genes | 5 | 5 | 6 | 6 | 5 | 7 | 5 | 10 | 6 |
| Mean Reads per UMI per Targeted Gene | 410,82 | 429,3 | 339,06 | 407,35 | 375,54 | 346,4 | 284,47 | 296,79 | 275,35 |
| Mean Reads per UMI per Non-Targeted Gene | 1,53 | 1,62 | 1,48 | 1,68 | 1,4 | 1,44 | 1,72 | 1,55 | 1,56 |
| Fraction of Reads Removed by UMI Filtering | 0,10% | 0,10% | 0,10% | 0,10% | 0,10% | 0,10% | 0,10% | 0,10% | 0,10% |
| Reads per UMI threshold for UMI filtering | 8 | 8 | 7 | 8 | 7 | 7 | 6 | 6 | 6 |

**Table S3:** Sample information regarding MERFISH experiments.

| MERSCOPE slide | Section ID | Animal | Section | Behavioral group | Tissue quality | MERSCOPE aquisition quality | Comment |
| --- | --- | --- | --- | --- | --- | --- | --- |
| A | AnimalA1_1 | Animal A1 | 1 | Recall | Good | Good | Kept for all analyses |
| A | AnimalA1_2 | Animal A1 | 2 | Recall | Good | Good | Kept for all analyses |
| A | AnimalB1_1 | Animal B1 | 1 | Context B | Good | Good | Kept for all analyses |
| A | AnimalB1_2 | Animal B1 | 2 | Context B | Good | Good | Kept for all analyses |
| A | AnimalHC1_1 | Animal HC1 | 1 | No recall | Good | Good | Kept for all analyses |
| A | AnimalHC1_2 | Animal HC1 | 2 | No recall | Good | Good | Kept for all analyses |
| B | AnimalA2_1 | Animal A2 | 1 | Recall | Good | Good | Kept for all analyses |
| B | AnimalA2_2 | Animal A2 | 2 | Recall | Good | Good | Excluded from DG spatial aggregation score analysis |
| B | AnimalB2_1 | Animal B2 | 1 | Context B | Good | imaging artifact affecting Snap25 | Excluded from DG spatial aggregation score analysis |
| B | AnimalB2_2 | Animal B2 | 2 | Context B | Good | imaging artifact affecting Snap25 | Excluded from DG spatial aggregation score analysis |
| B | AnimalHC2_1 | Animal HC2 | 1 | No recall | Good | imaging artifact affecting Snap25 | Excluded from DG spatial aggregation score analysis |
| B | AnimalHC2_2 | Animal HC2 | 2 | No recall | Good | imaging artifact affecting Snap25 | Excluded from DG spatial aggregation score analysis |
| D | AnimalA3_1 | Animal A3 | 1 | Recall | processing-related artifacts | Good | Excluded from all analyses |
| D | AnimalA3_2 | Animal A3 | 2 | Recall | processing-related artifacts | Good | Excluded from all analyses |
| D | AnimalB3_1 | Animal B3 | 1 | Context B | Good | Good | Kept for all analyses |
| D | AnimalB3_2 | Animal B3 | 2 | Context B | Good | Good | Kept for all analyses |
| D | AnimalHC3_1 | Animal HC3 | 1 | No recall | processing-related artifacts | Good | Excluded from all analyses |
| D | AnimalHC3_2 | Animal HC3 | 2 | No recall | processing-related artifacts | Good | Excluded from all analyses |
